# Increased stiffness alters human glial differentiation and gene expression in a hybrid ECM-axon biomimetic model of chronic demyelination

**DOI:** 10.64898/2026.12.29.777334

**Authors:** Ace Alcantara, Bowen Luo, Joseph Lawrence, Michelle Franco, Deep Parikh, Hongjun Wang, Carmen Melendez-Vasquez

**Affiliations:** Hunter College of The City University of New York; Graduate Center of The City University of New York; Stevens Institute of Technology

## Abstract

We have previously demonstrated that demyelination changes tissue stiffness in both human and rodent brains. In cases of chronic inflammatory damage to the CNS, such as is seen in multiple sclerosis (MS), myelin loss and axonal degeneration is accompanied by localized accumulation of extracellular matrix (ECM), which had been linked to increase in tissue stiffness. Although, this increase in stiffness negatively impacts differentiation of rodent oligodendrocyte progenitor cells (OPC) into mature oligodendrocyte (OL); there is very limited information on whether this mechanical response holds true for human OL. This study aims to determine how change in stiffness affect the proliferation, survival and differentiation of human OPC derived from induced pluripotent stem cells (iPSC). Using mechanically tunable hydrogels in combination with DRG-derived axons or axons mimics (microfibers), we found that, increased stiffness inhibited human OPC/OL differentiation. This response was variable across cells lines but reproducible when human glia was cultured in the presence of axons or axons mimics. We also found that astrocytes are enriched in substrates mimicking the increased ECM stiffness observed in chronic demyelination (CDL). Single nuclei sequencing (snRNA-seq) of 20,207 quality-controlled nuclei from two iPSC lines derived from healthy donors, identified 16 cell clusters. Across both donors, increased CDL-like stiffness was associated with relative increases (∼40–119%) of astrocyte progenitor- and astrocyte-associated clusters and a ∼ 32% decrease in a cycling progenitor/OPC-like cluster. DEG analysis identified two OL-lineage clusters with >300 donor-concordant differentially expressed genes. Genes associated with translation/ribosome synthesis, were over-represented in stiffer-CDL conditions, whereas genes associated with intracellular trafficking and small-GTPase-regulatory pathways, were under-represented. Further analysis of these populations revealed fewer nuclei with detectable myelin-associated transcripts under CDL stiffness, despite higher expression among marker-positive nuclei. Increased expression of genes associated with phosphatidylcholine biosynthesis and positive regulation of lipid localization was accompanied by decreased expression of genes associated with sterol transport and cholesterol efflux, suggesting that alterations in lipid handling and intracellular trafficking may contribute to impaired OL differentiation. Comparison of the *in vitro* iPSC-stiffness transcriptional signatures with two published human MS white-matter transcriptomic datasets revealed shared gene-expression changes enriched in ECM remodeling and developmental cell-lineage programs. Collectively, these findings support a model in which increased ECM stiffness in chronic demyelination favors an astrocyte-enriched environment that is less permissive for human OL differentiation and may contribute to remyelination failure in chronic MS.

## BACKGROUND

Oligodendrocytes (OL) are the myelin producing cells in the CNS. Myelin is a specialized membrane that acts as an insulator to facilitate the fast propagation of electrical impulses along neuronal axons. Myelin also provides metabolic support to neurons to maintain normal axon transport and long-term survival^1^. Damage to oligodendrocyte and myelin (demyelination) such as that seen in multiple sclerosis (MS) leads to conduction failure and axonal degeneration as the disease progresses. While the initiating event is not known, the damage involves an inflammatory assault on the CNS white matter by immune cells, including autoreactive B and T cells and activated macrophages^2^. Following an acute event of demyelination, oligodendrocyte progenitor cells (OPC) differentiate into mature OL which then remyelinate the axons^3^. Although, OPC differentiation events occur constitutively and are not increased by OL loss, demyelination increases the proportion of successful differentiation events^4^. However, chronic damage to myelin and OL, as seen in progressive MS, leads to decreasing remyelination capacity by OPC and ultimately results in remyelination failure. The cause(s) for this failure and the need for therapies targeting myelin repair remain unresolved ^5,6^.

In determining factors that affect OL behavior in health and disease, there is a need to study their direct environment. The extracellular matrix (ECM) in the CNS is a network of molecules known to regulate the development and function of glial cells and neurons^7,8^. Changes in ECM protein composition and deposition following demyelination are known to prevent OL maturation and remyelination^7,9–11^. These changes also affect the mechanical properties of the CNS in ways that are very specific to the type of insult and disease stage^12–16^. We have previously reported that demyelination changes the mechanical properties of rodent and human brain. We found that acute demyelinated lesions (ADL) which are capable of remyelination, are softer that normal appearing white matter (NAWM); while chronically demyelinated lesions (CDL), which do not remyelinate, are 3-4 times stiffer than the adjacent NAWM^14^. Since work from our lab and others have shown that OPC/OL are mechanosensitive^17–20^, it is feasible that changes in the mechanical properties of the ECM, directly impact the ability of OPC to differentiate and remyelinate following myelin loss. Specifically, rodent OPC display decreased proliferation, branching complexity and decreased rate of differentiation in response to increasing substrate stiffness^15,19,21,22^. Decreased OPC proliferation and differentiation in stiffer CDL, would lead to a decrease in the number of myelin producing OL, thus affecting the regenerative response and contributing to remyelination failure. However, OPC/OL do not encounter changes in ECM stiffness in isolation, and the geometry and topography of surrounding axons represent an additional physical cue within the white matter microenvironment. Studies using rodent OPC and artificial axons have demonstrated that axon-scale physical cues can support oligodendrocyte ensheathment and wrapping^23–25^. Together, these findings support examining the influence of ECM mechanical properties within a context that also incorporate axons or axon-mimetic cues.

Studies focused on human OPC/OL and their response to mechanical stimuli are scarce. One such study has shown that migration and differentiation of iPSC-derived human OPC can be promoted or inhibited by increased substrate stiffness depending on the donor^26^. Mechanical responses observed in rodent OPC might not fully translate to human OPC due to interspecies differences and the distinct pathological environment where adult remyelination occurs. For example, human myelination differs from rodent myelination in terms of developmental timelines^27^, myelin turnover rates^28^, protein composition^29^ and disease-associated responses^30^. These fundamental discrepancies underscore the urgent need for human-relevant models to more accurately evaluate remyelination strategies and to overcome the translational gap^31–36^. Despite advances in modeling human OL biology, iPSC-derived models often generate heterogeneous and transitional cell populations that are not fully captured by canonical marker-based approaches alone. This heterogeneity complicates the interpretation of differentiation and lineage progression within these systems. Single-nucleus RNA sequencing (snRNA-seq) provides an unbiased approach to resolve this complexity by enabling identification of transcriptionally distinct cell states and comparison of condition-specific responses within defined populations.

To address these issues, we differentiated OPC from human induced pluripotent stem cells (hiPSC) and cultured them in mechanically tunable substrates which mimicked the stiffness of MS lesion while incorporating axonal or axon mimetic topological cues. We found that increasing substrate stiffness inhibits human glia differentiation and maturation, and that the presence of axons or axon-mimics is crucial to reproduce this response across different donors’ cell lines. Using this hybrid ECM (hydrogel) plus axons (microfibers) biomimetic platform, in combination with snRNA-seq, we were able to identify specific human OL populations that are affected by increased stiffness and characterize their transcriptome. This approach enabled an unbiased, donor-aware comparison of condition-specific transcriptional programs within defined cell states. We now report that human OL-lineage cells grown on stiffer substrates acquire a donor-concordant, translation/ribosome-enriched transcriptional program accompanied by reduced expression of genes associated with intracellular trafficking and signaling pathways linked to regulated OL differentiation. Together with increased astrocyte enrichment and immune/signaling-associated features, our findings suggest that increased stiffness in CDL promotes a glial state that is less permissive for OL maturation. Comparison with published MS transcriptomic datasets further identified shared stiffness- and disease-associated transcriptional features across multiple neural and glial populations, including reproducible enrichment of genes associated with extracellular-matrix and developmental programs. Collectively, our findings support the idea that increased ECM stiffness is a key factor contributing to impaired of OPC/OL differentiation in chronically demyelinating lesions and highlights the importance of optimizing mechanical signaling on the design of effective cell-based therapies aimed to overcome remyelination failure in the context of chronic tissue damage.

## MATERIALS AND METHODS

### Generation of human glia from iPSC cell lines

Three human iPSC lines (hiPSC) (050659-01-MR, 051121-01-MR and 051104-01-MR) derived from biopsies of healthy individuals were obtained from New York Stem Cell Foundation. These lines have been previously validated and tested for their capacity to generate human OPC (hOPC) *in vitro* and *in vivo*^37,38^. Aliquots of each hiPSC line (80,000-100,000) were seeded in 6-well plates coated with Stemflex (Gibco, catalog no. A3349401) in mTeSR1 medium (StemCell Technologies, cat. no. 05850) containing 10 μM Y27632 (Stemgent, cat. no. 04-0012) for 24 h. The media was replaced daily until the colonies reached 100-250 μm in diameter. At this point cultures were changed to neural induction media until they reached confluency (approximately 8 days). Afterwards, N2 media was introduced for 4 days, until 3D structures occupy most of the plate. Cultures were mechanically dissociated and transferred into two wells of Corning Costar ultra-low attachment 6-well plates (Millipore Sigma, cat. no. 3471) and kept in suspension with N2B27 media for 8 days and then changed to PDGF media for 10 days. Neurospheres (300 to 800 μm in diameter) consisting of a mixed, immature glial cell population were frozen for later use or used fresh for experiments. Media formulations were prepared as previously described^37^ and are summarized in **Supplementary Table S1**.

### Preparation of ECM protein hydrogel substrate of varying stiffness

Polyacrylamide (PAA) hydrogels of different stiffness were prepared as previously described^19,39^. Briefly, 12mm #1.5 coverslips (Thomas Scientific, catalog no. 1217N79) were cleaned with NaOH overnight and made hydrophilic by coating with 3-aminoproyltirimethoxysilane (Sigma, catalog no.281778) and incubated with 0.5% glutaraldehyde (EMscience, catalog no.5026223) for 30 minutes at room temperature. PAA-bis acrylamide solutions were mixed to mimic the stiffness of acute demyelinated lesions (ADL) <1 kPa (3% acrylamide 0.06% bis-acrylamide); normal appearing white matter (NAWM) ∼1.5kPa (7.5% acrylamide 0.05% bis-acrylamide), and chronic demyelinated lesions (CDL) ∼6-8kPa (5% acrylamide 0.3% bis-acrylamide). To start polymerization, 6μM of PAA-bis solutions mixed with ammonium persulfate and tetramethylethane-1,2-diamine were pipetted onto treated coverslips. PAA gels were functionalized by crosslinking with Sulfo-SANPAH (Pierce, catalog no PI2589) under 365-nm UV for 5 minutes and incubated with 1:400 Matrigel (corning, catalog no. CB-40230A) overnight at 37 °C before cell seeding. The mechanical properties of various PAA hydrogels were measured by atomic force microscopy to confirm the desirable stiffness range.

### Proliferation experiments in PAA hydrogels

Four neurospheres (300-800 µm) were seeded in PAA hydrogels of different stiffnesses and cultured in PDGF media for 3 weeks (**Fig. 1A**). Cultures were fixed with 4% PFA and stained with Ki67 (1:200 Millipore catalog no. 4190), Olig2 (1:500 Sigma catalog no. AB9610) and DAPI to identify proliferative oligodendrocyte lineage cells and number of cells attached. For quantifications, a total of 15 fields (5 fields per culture/ 3 cultures per cell line/per stiffness condition) were acquired using a Leica DMI4000 microscope (N PLAN 10x/0.25 DRY). Image analysis was performed using Imaris version 10.0. Statistical analysis (Mixed-effects model, Dunnett’s test) was performed using Prism software version 10.4.2.

**Figure. 1.**
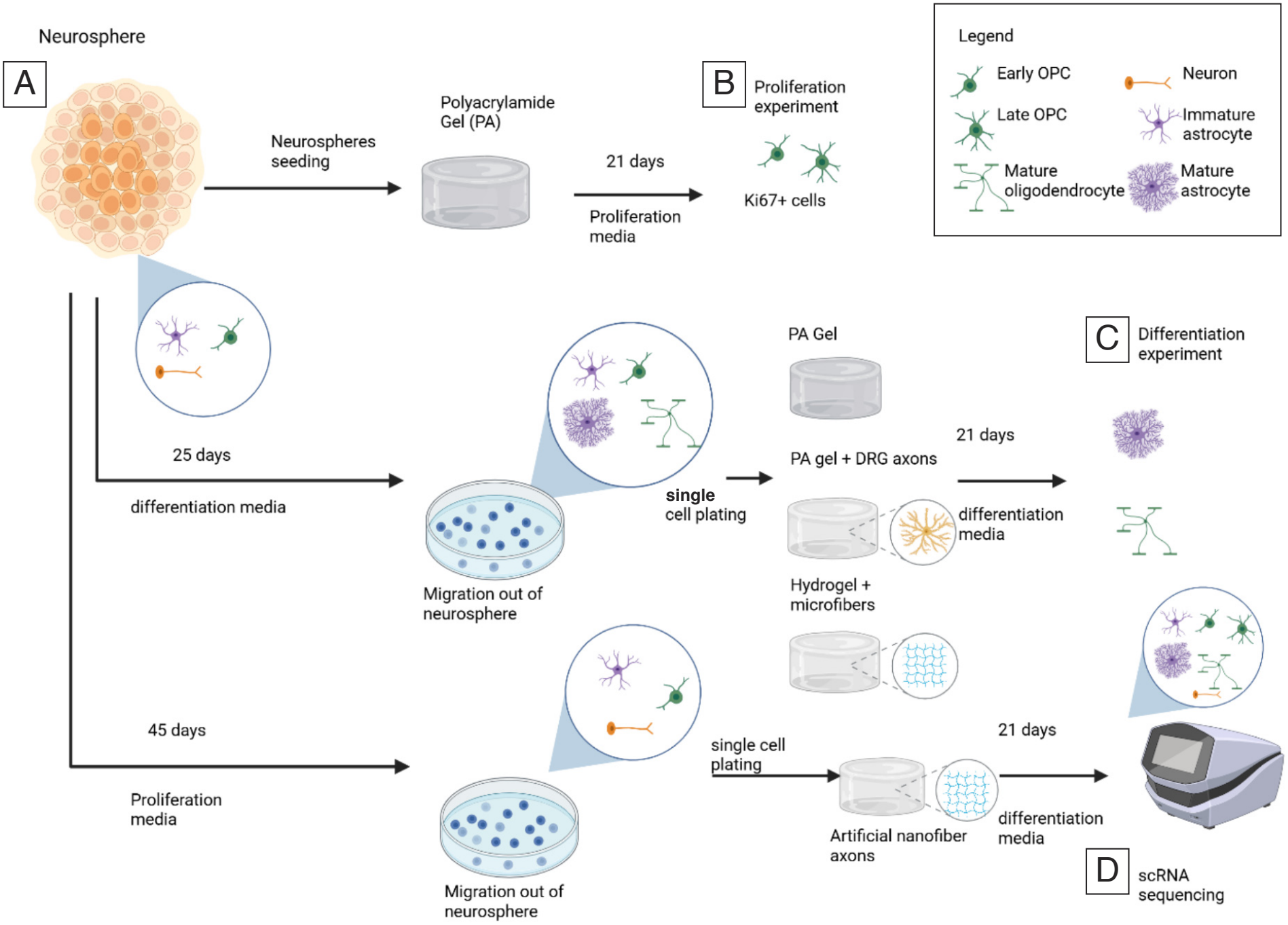
Experimental design for testing the responses to substrate stiffness and axonal cues of human iPSC-derived glia. **A**. Timeline of human iPSC-derived glia cultures starting from the multipotent neurosphere stage. The different cell types that can be obtained are indicated in the legend. **B**. Proliferation (Ki67+ cells) was tested by plating neurospheres into tunable polyacrylamide hydrogels (PAA) mimicking healthy (NAWM), acute (ADL) and chronically demyelinated (CDL) lesions. **C**. For differentiation experiments, dissociated cells were plated in tunable PAA gels with or without live or artificial axons. Cultures were stained for OLIG2 (OL-lineage), GFAP (astrocytes) and O4 (early mature OL) **D**. Single-nuclei transcriptome (snRNA-seq) analyses were performed from cells grown in hybrid substrates consisting of HAMA/GelMA hydrogels mimicking healthy and chronically demyelinated ECM and artificial axons (PLCL microfibers).

### Differentiation experiments in PAA/hydrogels

Twenty-five neurospheres (300-800µm) were seeded in 6 well plates coated with poly-L-ornithin (Sigma catalog no. 3655) and laminin (Gibco, catalog no. 23017015). The cultures were maintained in glial medium for 25 days. Single cells suspensions were obtained by incubation with Accutase for 40 min (Life Technologies, catalog no. A11105-01) and frozen for later use (**Fig. 1B**). Frozen aliquots of dissociated cells (50,000-80,000 cells), containing a mix population of OPCs, early differentiating OL and astrocytes, were seeded in PA hydrogels of different stiffness and cultured in glial medium for 2-3 weeks. Cultures were live-stained with Live Dead cell kit (Invitrogen catalog no. L-3224), to assess cell survival or with O4 supernatant (1:25 gift from Moses Chao lab), to identify early mature oligodendrocyte. Cultures were post-fixed with 4% PFA and stained with Olig2 and GFAP (1:300 Cell Signal catalog no. 3670s) to identify immature and mature oligodendrocytes and astrocytes respectively. Cultures were imaged using Leica DMI4000 microscope (N PLAN 10x/0.25 DRY or HC PL FLUOTAR L 20x/0.40 DRY). Selected cultures were also imaged using a confocal Zeiss AxioObserver.Z1 (PLAN-APOCHROMAT 10x/0.45 M27). Image analysis was performed using Imaris 10.0. For quantification of cell survival, 15 fields (5 fields per culture/ 3 cultures per cell line/ stiffness condition) were acquired. For quantitation of cell differentiation, 27 fields (9 fields per culture/ 3 cultures per cell line/ stiffness condition) were acquired. Statistical analysis (Mixed-effects model, Dunnett’s or Tukey’s test) was performed using Prism software 10.4.2.

### Culture of dorsal root ganglia neurons in PAA hydrogel

For differentiation studies in the presence of axons, dorsal root ganglion (DRG) explants were collected from E16 rat spinal cords following the established lab protocols^40,41^ and plated in PAA hydrogels tuned to the stiffness of 0.48kPa (soft; ADL), 1.5kPa (normal, NAWM) and 6.67kPa (stiff, CDL) as detailed above. Neurons were allowed to extend a network of neurites for 19-21 days prior to adding human dissociated glial cell cultures and kept in glial media for 2-3 weeks (**Fig. 1C**). Cultures were live stained with O4 (1:300 R&D systems catalog no. MAB1326) to identify early mature oligodendrocyte. Cultures were then fixed with 4% PFA and stained with Olig2 and GFAP (1:300 Cell Signal catalog no. 3670s) to identify oligodendrocyte cell lineage and astrocytes, respectively. Cultures were imaged and analyzed as described above.

### Artificial ECM-axon biomimetic cultures

For differentiation studies with axon mimics, poly-l-lactide-co-caprolactone microfibers (PLCL; 50:50 molar ratio) were fabricated using electrospinning within the range of myelinated CNS axons (1-1.5 μm in diameter). Electrospinning was performed using a high-voltage power supply with an applied voltage of 6 kV and a constant flow rate of 0.5 mL/h. Fibers were collected onto a paper ring and dried overnight under vacuum at room temperature to remove residual solvent. Fibrous mats were then transferred to the top of hyaluronic acid/gelatine (HAMA/GelMA) hydrogels (see below). The paper ring allowed direct contact between the central, unsupported fiber surface and the hydrogel thus cells seeded on these hybrid substrates could interact directly with the microfibers. All electrospinning processes were conducted under controlled ambient conditions, with a relative humidity of 20-50% and a temperature range of 20-28 °C, to ensure reproducible fiber morphology. Scaffold morphology and fiber dimensions were characterized by scanning electron microscopy (SEM). Fiber diameters were measured from SEM micrographs using ImageJ software (National Institutes of Health, USA), with a minimum of 50 fibers measured per sample across at least three independent images.

To recapitulate the ECM stiffness of white matter lesions, hyaluronic acid methacrylate (HAMA) and gelatin methacryloyl (GelMA) hydrogels were synthesized as previously described^42,43^ with some modifications. HAMA alone or HAMA/GelMA blends were prepared at varying polymer concentrations to yield hydrogels with stiffnesses approximating normal-appearing white matter (NAWM, ∼1.6 kPa), acute demyelinated lesions (ADL, ∼0.7 kPa), and chronically demyelinated lesions (CDL, ∼8.3 kPa). Lyophilized HAMA and GelMA powders were dissolved at the appropriate concentrations in phosphate-buffered saline (PBS) containing the photoinitiator lithium phenyl-2,4,6-trimethylbenzoylphosphinate (LAP, 0.25% w/v). After complete dissolution, the precursor solutions were cast to form hydrogel layers of approximately 200 µm thickness and photocrosslinked by exposure to 395 nm UV light for 2 min. Due to the high swelling ratio characteristic of HAMA-containing hydrogels, all hydrogels were incubated in PBS at 37 °C for 7 days to reach swelling equilibrium prior to cell culture experiments. This equilibration step ensured that the mechanical properties experienced by cells reflected the physiologically relevant, fully swollen state. Hydrogel stiffness was tested and confirmed by compression test with Chatillon TCD110 Series force measurement system and expressed as Young’s modulus (E).

Prior to cell seeding, the hybrid hydrogel-microfibers substrates were functionalized with Geltrex (Thermo Fischer cat. A4000046803) diluted 1:100 in cold DMEM/F12, for 30 min at 37 °C. Dissociated human glial cells (50,000-80,000 cells) were added to the axon mimetic hydrogel constructs and kept in glial media for 2-3 weeks (**Fig. 1C**). Cultures were live stained with O4, to identify early mature oligodendrocyte. Cultures were then fixed with 4% PFA and stained with Olig2 and GFAP (1:300 Cell Signal catalog no. 3670s) to identify oligodendrocyte cell lineage and astrocytes respectively. Cultures were imaged and analyzed as described above.

### Nuclei isolation for single-nucleus RNA sequencing

For transcriptomic studies, dissociated human iPSC-derived glial cells were generated using the long differentiation protocol as described^37^ (**Fig1 D**). Hybrid hydrogel (ECM) + microfibers (axon-mimics) substrates mimicking NAWM and CDL stiffness were prepared in 25 mm glass coverslips and transferred to 6 cm-well plates. Dissociated glial cells (∼3×10^5^) were seeded in each well and maintained in glial differentiation medium for 2-3weeks before nuclei isolation (2 cultures/cell line/experimental condition).

Nuclei were isolated using the 10x Genomics Chromium Nuclei Isolation Kit with some modifications. All reagents were freshly prepared and kept on ice during the procedure. Lysis buffer was added directly to each culture well, and cultures were incubated on ice for 10 min. Microfibers were gently peeled from the hydrogel surface into a clean 6-well plate for an additional 10 min incubation in lysis buffer with gentle shaking at 4 °C, to facilitate the collection of nuclei from cells that might remain attached to the fibers. Lysates were combined and transferred to a pre-chilled nuclei isolation column and filtered by centrifugation at 16,000 rcf for 20 sec at 4 °C. The nuclei-containing flow-through was collected and centrifuged at 700 rcf for 10 min at 4 °C. After removing the supernatant, the nuclei pellet was washed, centrifuged at 500 rcf at 4 °C, and resuspended in 50 µl of wash and resuspension buffer. Viable nuclei were counted using trypan blue and samples containing 20,000 to 35,000 nuclei (400-700 nuclei/μl) were prepared and submitted to the CUNY Advanced Science Research Center core facility for 10x Genomics single-nucleus RNA sequencing.

### snRNA-seq data processing and computational analysis

Single-nucleus RNA sequencing was performed on biomimetic cultures from two healthy human iPSC lines (104 and 121) maintained under NAWM- and CDL stiffness conditions, generating one sequencing library per donor and condition (four libraries). Cell Ranger-filtered matrices (Cell Ranger v9.0.1; GRCh38; Single Cell 3′ v3 chemistry) were imported into Seurat v5.2.0 in R v4.4.1^44^. Following quality-control filtering, libraries were normalized individually with SCTransform, integrated, and analyzed by principal component analysis, Louvain clustering and UMAP ^45,46^. Cluster identities were assigned using canonical markers, cluster-enriched genes, lineage-associated gene-program scores and cell-cycle activity, supported by comparisons with published human CNS references ^47,48^. Processing, clustering and annotation parameters are provided in **Supplementary Methods S1–S2**; library-level recovery is summarized in **Supplementary Table S2**.

Cluster representation was calculated separately for each donor and condition as the number of nuclei assigned to a cluster divided by the total quality-controlled nuclei in that library. Within each donor, the relative change under CDL stiffness was calculated as 100 × (CDL fraction − NAWM fraction) / NAWM fraction. Clusters showing ≥30% change in the same direction in both donors were selected for the descriptive composition analysis.

Within each cluster and donor, CDL-versus-NAWM differential expression was evaluated using the Seurat RNA assay and FindMarkers (v5.3.0; Wilcoxon rank-sum test;^44^). Donor-concordant genes required Bonferroni-adjusted P ≤ 0.05 and log₂ fold change >0.05 in both donors for higher expression under CDL, or <−0.05 in both donors for lower expression under CDL. The resulting gene sets were examined separately using Gene Ontology Biological Process and Reactome over-representation analysis ^49–51^,with Benjamini–Hochberg adjustment of enrichment P values^52^. Detailed expression-testing and pathway-analysis settings are provided in **Supplementary Methods S3–S4.**

To investigate maturation-associated transcription within C0 (COP) and C4 (OPC 1), we quantified the percentage of nuclei expressing established myelin-associated markers and their mean normalized expression among marker-positive nuclei. Lipid-associated transcription was examined using externally curated gene programs restricted to OL-supported genes. Comparisons between stiffness conditions were performed separately within each donor and cluster using Fisher’s exact or Wilcoxon rank-sum tests, followed by Benjamini–Hochberg correction ^52^. Gene-program definitions, membership selection, normalization and sensitivity analyses are provided in **Supplementary Methods S5, Supplementary Figs. S6–S7 and Supplementary Table S4**.

### Comparison with published MS transcriptomic datasets

#### hiPSC and human expression signatures

To determine whether stiffness-associated transcriptional changes in our cultures resemble those observed in human MS white matter, we compared our whole-culture snRNA-seq profiles with published datasets from Lerma-Martin et. al. ^53^ (GSE279180) and Macnair et. al.^54^ (EGAD00001009169). Raw RNA counts were aggregated within each of the four donor–condition iPSC libraries to generate pseudobulk expression profiles. Following gene filtering and TMMwsp normalization, CDL-minus-NAWM expression differences were calculated separately for donors 104 and 121 and averaged with equal donor weight^55,56^. Human MS-versus-control expression differences were estimated using donor-aware pseudobulk analyses, with robust edgeR quasi-likelihood models for Lerma-Martin chronic lesions and voom/limma models for Macnair MS lesions and, separately, MS normal-appearing white matter (NAWM). The Macnair analyses accounted for age, sex, and postmortem interval, as well as repeated tissue regions from individual donors where applicable^57,58^. Spearman correlations across shared expressed genes were used to assess correspondence between stiffness-associated and disease-associated transcriptional changes.

To identify shared gene-expression changes, genes were ranked independently within each human lesion cohort according to their correspondence with the iPSC stiffness response. The highest-ranked 10% of eligible genes were retained when expression changed in the same direction in both iPSC lines and the corresponding human cohort, with an absolute iPSC expression difference of at least 0.10 log₂ counts per million (CPM) in each donor. Genes meeting these criteria in both human lesion cohorts formed the shared directional candidate set. Pathway over-representation analyses were performed separately for each cohort and expression direction using MSigDB Hallmark and Reactome annotations. Pathways were selected for shared presentation when they exhibited Benjamini–Hochberg-adjusted FDR < 0.05 and at least three contributing genes in both human cohorts ^52,59,60^. Additional computational procedures are detailed in the Supplementary Methods.

## Data Availability

The single-nucleus RNA sequencing data generated in this study have been deposited in the NCBI Gene Expression Omnibus (GEO) under accession number GSE359218. The external human multiple sclerosis transcriptomic datasets analyzed in this study were obtained from Lerma-Martin et al. (2024; GSE279180) and Macnair et al. (2025; EGAD00001009169), subject to their respective repository access requirements.

## Code Availability

Analysis scripts and workflow documentation supporting snRNA-seq processing, cluster annotation, differential expression, pathway enrichment, external MS transcriptomic comparisons, and figure generation are maintained in the project’s GitHub repository https://github.com/acealcantara/snRNA-seq--iPSC. Additional computational procedures and analysis parameters are described in the Supplementary Methods.

## Generative AI disclosure

Generative AI tools, including OpenAI Codex and ChatGPT, were used to assist with code drafting, debugging, workflow organization, documentation, and manuscript editing. All analyses were executed using the stated software packages, scripts, and parameters. All code, outputs, figures, scientific interpretations, citations, and final manuscript text were reviewed and verified by the authors.

## RESULTS

### Substrate stiffness does not affect attachment, survival, or proliferation of human glial cells in PA hydrogels

To investigate whether substrate stiffness influences cellular responses that might confound subsequent analyses of human glial cell differentiation, we seeded neurospheres (**Fig. 1 A,B**) or dissociated cells (**Fig. 1 A,C**) onto polyacrylamide (PAA) hydrogels mimicking three distinct stiffness conditions of human brain: acute demyelinated lesions (ADL, 0.48 kPa), normal-appearing white matter (NAWM, 1.5 kPa), and chronic demyelinated lesions (CDL, 6.67 kPa). These cultures contained a mixed population of glia (oligodendrocyte and astrocyte lineage) as well as immature neurons.

After 21 days in culture, we assessed cell attachment by quantifying the total number of cells (DAPI+) that adhered to the PAA hydrogels. The average number of attached cells per field was comparable across all stiffness (ADL: 134 +/-46 NAWM 130 +/-68 CDL 122 +/-5) (**Fig. S1A**), indicating that substrate stiffness did not significantly affect the attachment of human glial cells to PAA hydrogels. We next examined cell viability across different stiffnesses. Although overall survival of human glial cells was significantly reduced in PAA hydrogels compared to standard glass coverslips coated with polyornithine/laminin (data not shown), cell survival was similar across all PAA hydrogel stiffness tested (ADL: 44 ± 12%; NAWM: 40 ± 12%; CDL: 36 ± 21%; mean ± SD) (**Fig. S1B**).

To determine whether substrate stiffness impacted cell proliferation, we quantified Ki67+ cells as a marker of actively dividing cells. The total percentage of Ki67+ cells was similar across all stiffness conditions (ADL: 51 ± 1.1%; NAWM: 51 ± 11%; CDL: 56 ± 4.5%; mean ± SD) (**Fig. S1C**). Furthermore, the proportion of proliferating oligodendrocyte lineage cells (Ki67+/Olig2+) was also unaffected by PAA stiffness (ADL: 78 ± 4%; NAWM: 76 ± 9.5%; CDL: 77 ± 6%; mean ± SD) (**Fig. S1D**).

Collectively, these results demonstrate that substrate stiffness mimicking demyelinating lesions does not significantly affect the attachment, survival, or proliferation of human glial cells grown in the PAA hydrogel culture system.

### Substrate stiffness influences oligodendrocyte differentiation in a donor-dependent manner

We next investigated whether substrate stiffness influences the differentiation of human glial cells (**Fig. 1C**). We measure the number of OLIG2+ cells (oligodendrocyte lineage) and OLIG2+/ O4+ (early differentiating oligodendrocytes) in mixed glial cultures grown in PAA hydrogels. We found that the overall percentage of OLIG2+ cells (**Fig. 2A**) remained comparable across different stiffnesses (ADL: 34 ± 13%; NAWM: 36 ± 2.5%; CDL: 36 ± 3%, mean ± SD). By contrast, the percentage of O4+ cells (**Fig. 2B**) showed a trend towards decreasing differentiation (ADL: 56 ± 7.5%; NAWM: 71 ± 18%; CDL: 38 ± 20%; mean ± SD) in matrices mimicking demyelination, with CDL conditions showing the larger effect (58% reduction compared to 21% in ADL).

**Figure 2.**
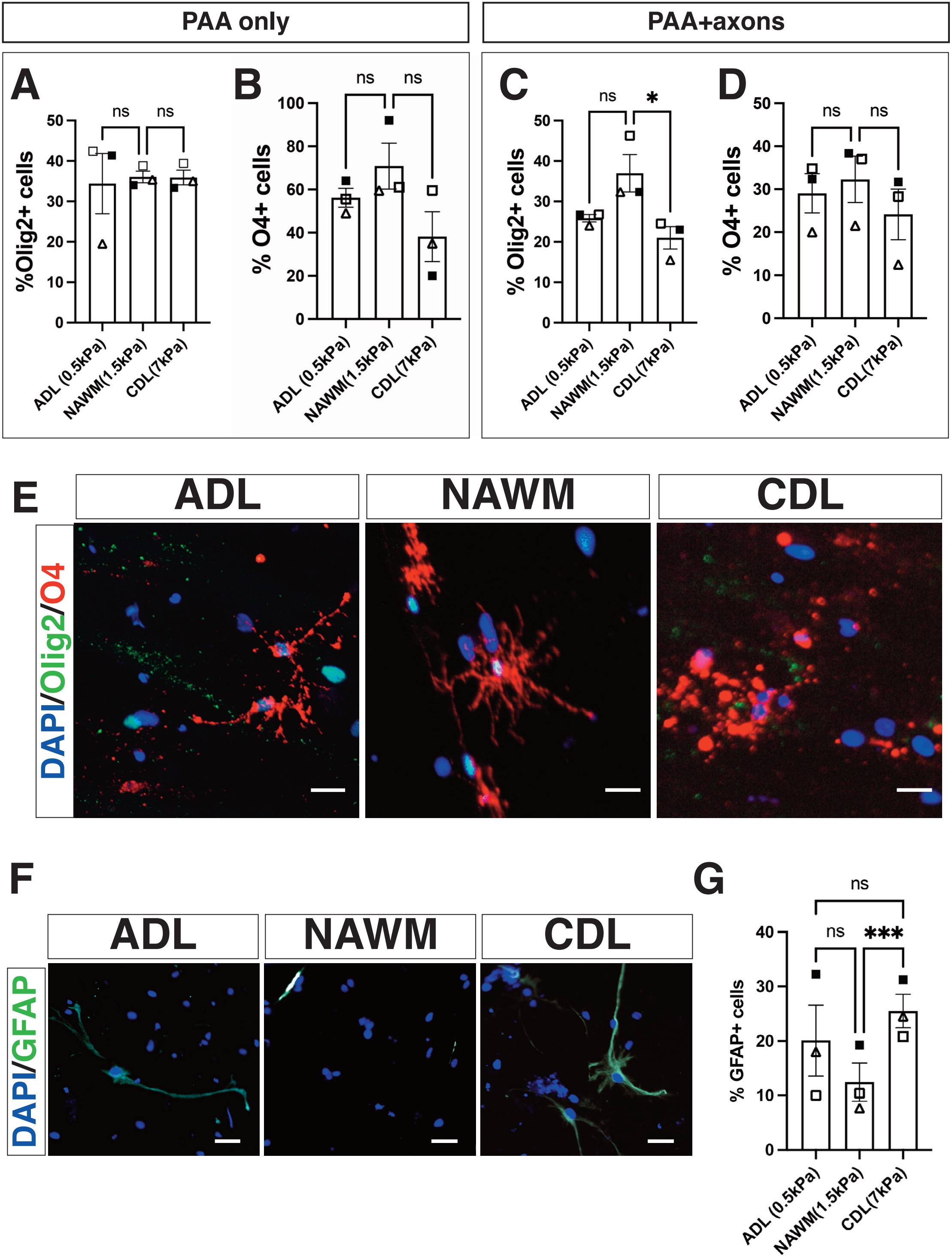
Increased matrix stiffness inhibits human oligodendrocyte differentiation and increases astrocyte numbers in the presence of DRG-axons. A-B. Quantitation of oligodendrocytes lineage (OLIG2+) and early mature OL (O4+) plated in hydrogel in the absence of axons. C-D. Quantitation of oligodendrocytes lineage (OLIG2+) and early mature OL (O4+) plated in hydrogel in the presence (+) of axons. Data represents the mean+/-SEM of 3 biological replicates (2-5 coverslip per experimental condition per cell line). Total cells counted: 250-6000 per culture. Mixed-effects model with Dunnett’s test (*p=0.02). E. Representative images of oligodendrocyte lineage (OLIG2+) and early mature oligodendrocytes (O4+) in co-culture with DRG neurons grown on PAA-hydrogels mimicking the stiffness of ADL, NAWM and CDL tissue. Scale bar: 50 mm. F. Representative images of astrocytes (GFAP+) cultured under ADL, NAWM, CDL stiffness conditions in the presence of DRG axons. Scale bar: 50 μm. G. Quantitation of astrocytes (GFAP+) in hydrogels mimicking ADL, NAWM and CDL stiffness in the presence of DRG-axons. Data represents the mean+/-SEM of 3 biological replicates (3-9 coverslip per experimental condition per cell line). Total cells counted: 1300-6000 per culture. Mixed-effects model with Dunnett’s test (*** p=0.0001).

Further analysis revealed substantial variability among the response of individual cell lines to changes in substrate stiffness. We found that cell line 659 exhibited a 38% decrease in OLIG2+ cells with increasing stiffness (ADL: 41 ± 3% - NAWM: 34 ± 10% - CDL: 26 ± 16%) while cell line 104 showed a modest 7% decrease from ADL to CDL (ADL: 42 ± 15% - NAWM: 39 ± 19% - CDL: 39 ± 18%). In contrast, cell line 121 displayed a reverse trend with increased OLIG2+ cells at a higher stiffness (ADL: 20 ± 1% - NAWM: 35 ± 8% - CDL: 35 ± 5%). This represents an 80% increase from ADL to NAWM/CDL stiffness. Although O4+ measurements were also variable among cell lines, the individual lines showed a common tendency toward fewer O4+ cells under CDL stiffness (**Fig 2B**). The variability of the responses across individual donors might explain the lack of statistical significance when the data is pooled, suggesting that individual genetic backgrounds may influence the mechanosensitive response of human oligodendrocyte lineage cells as previously reported^26^. This variability has important implications for understanding heterogeneous responses to remyelination therapies in patients.

### Axonal topology modulates stiffness-dependent oligodendrocyte differentiation and creates consistent responses across cell lines

To investigate if the presence of axons modulates glial cell responses to substrate stiffness, we incorporated either DRG axons or electrospun axon-like microfibers onto hydrogels prior to the seeding of human glia. We have previously demonstrated that axons transmit the stiffness of underlying hydrogels to cells^40^, ensuring that stiffness remains the key experimental variable while providing relevant tissue-like topological cues. In contrast to the variable responses in hydrogel only cultures, we found that in the presence of axons, the inhibitory effect of increased substrate stiffness on oligodendrocyte differentiation became remarkably consistent across all three cell lines tested. Thus, the percentage of OLIG2+ cells showed a significant reduction at CDL stiffness (ADL: 26 ± 2%; NAWM: 37 ± 8%; CDL: 21 ± 5%; mean ± SD) (**Fig. 2C**). This represents 1.8× decrease (43%) from NAWM to CDL stiffness. Notably, the NAWM stiffness condition supported the highest percentage of OLIG2+ cells, suggesting that physiological brain stiffness provides an optimal mechanical environment for oligodendrocyte lineage development when appropriate axonal topology is present. In agreement with this interpretation, we found that in the presence of axons the percentage of O4+ cells (**Fig. 2D**) decreased at higher stiffness (ADL: 29 ± 8%; NAWM: 32 ± 9%; CDL: 24 ± 10%; mean ± SD), representing a 23% decrease from NAWM to CDL. Although these differences in the percentage of O4+ cells did not reach statistically significance, the pattern of reduced OLIG2+ and O4+ cells in CDL conditions was consistent and further confirmed by immunostaining of DRG axons and iPSC-derived glial co-cultures (**Fig. 2E**). Of note staining for O4 in these co-cultures showed decreased oligodendrocyte branching and fragmented membrane staining in ADL and CDL conditions compared to that of NAWM, indicating abnormal differentiation and/or association with microfibers. Collectively, these findings demonstrate that axonal topology plays a critical role in modulating human oligodendrocyte responses to substrate stiffness, changing from a highly variable donor-specific response into a consistent pattern of inhibition of differentiation in stiffness mimicking CDL.

### Pathological substrate stiffness promotes astrocyte enrichment in the presence of axons

To determine whether substrate stiffness also affects the abundance of astrocyte present in these cultures, we quantified GFAP+ cells in co-cultures of PAA hydrogels with axons (**Fig. 2F-G**). Quantification revealed that astrocyte populations were significantly affected by substrate stiffness. The percentage of GFAP+ cells was lowest at physiological NAWM stiffness and significantly elevated in both disease-like stiffness conditions (ADL: 20 ± 11%; NAWM: 12 ± 6%; CDL: 25.5 ± 5%; mean ± SD). This represents a 67% increase in GFAP+ cells at ADL stiffness and a 113% increase at CDL stiffness compared to NAWM conditions These results indicate that pathological substrate stiffness—whether representing acute (softer than NAWM) or chronic (stiffer than NAWM)—promotes astrocyte growth while physiological stiffness (NAWM) creates a more favorable environment for oligodendrocyte differentiation. This suggests that deviation from normal tissue stiffness in either direction may shift glial progenitor fate from oligodendrocytes differentiation toward astrocytes, potentially contributing to remyelination failure.

### Biomimetic culture platform reveals heterogeneous glial populations without global transcriptional segregation by stiffness

To begin understanding the molecular basis of human OL responses to changes in tissue stiffness we carried out a transcriptome study of human iPSC-derived glial grown on the hybrid hydrogel+microfibers platform to mimic both ECM stiffness and axonal topology (**Fig. 1D**). NAWM-like and CDL-like ECM stiffness conditions were selected for single-nucleus RNA sequencing (snRNA-seq) because this comparison captured the physiologically relevant NAWM baseline and the CDL environment commonly associated with remyelination failure in MS patients. In addition, we observe that in the presence of axonal cues, the transition from NAWM to CDL stiffness produced the most robust and reproducible differences across all cell lines, *i.e.:* reduced oligodendrocyte differentiation and increased astrocyte numbers in CDL conditions. Prior to nuclei isolation, we confirmed the presence of branched, early mature oligodendrocytes (OLIG2⁺/O4⁺) extending processes along microfibers in both conditions (**Fig. 3A**). Of note, similar to our observation in PAA-DRG axons co-culture system (**Fig. 2E**), oligodendrocyte processes in the CDL conditions in this platform appeared shorter than in the NAWM conditions, confirming that human cells interact with the hybrid biomimetic substrate in a physiologically relevant manner.

**Figure 3.**
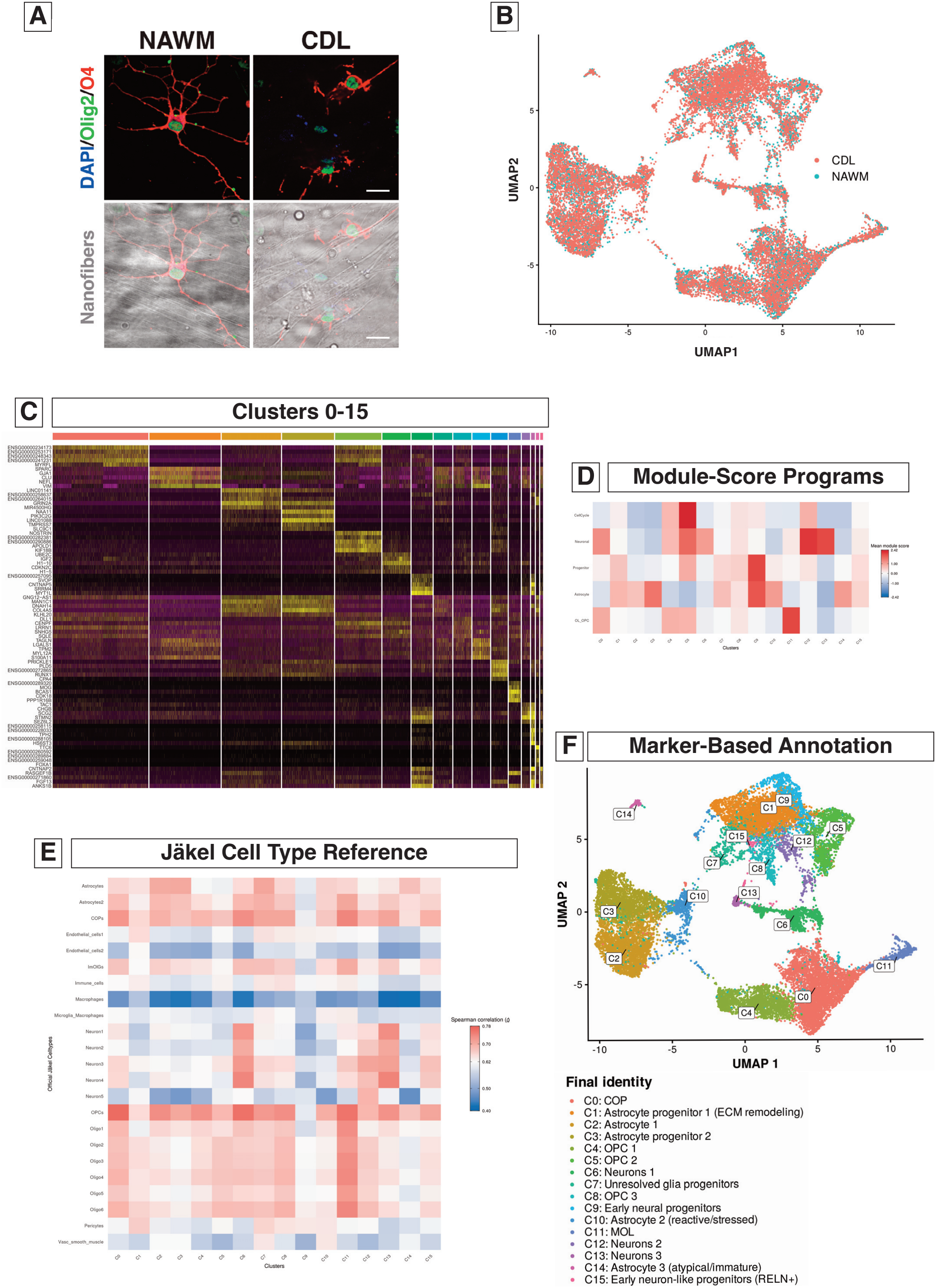
Transcriptome analyses of human iPSC-derived glia cultured in a hybrid biomimetic hydrogel/microfiber platform indicate the presence of heterogeneous cell populations with complementary annotation. A. Representative images of early mature oligodendrocytes (OLIG2+,O4+) in hydrogel/microfiber substrates mimicking NAWM and CDL stiffness. Scale bar: 10 mm. B. Uniform manifold approximation and projection (UMAP) of 20,207 quality-controlled nuclei obtained from four libraries (2 per donor/ 2 condition). NAWM in cyan and CDL in coral. Detailed sample level quality control metrics are provided in Supplementary Table 2. C. Heatmap confirming the distinct transcriptional identity of the 16 clusters detected. The top 5 marker genes per cluster are shown. D. Cluster means for five prespecified Seurat AddModuleScore programs: cell cycle, neuronal, progenitors, astrocytes and OL/OPC. Red and blue indicate higher and lower module scores, respectively; white denotes a score of zero. Gene-set inputs are listed in Supplementary Fig. 2A. E. Secondary reference validation by Spearman correlation of unscaled cluster-average expression with the 23 official Jäkel reference cell types, using 14,232 shared expressed genes and 17,799 matched reference nuclei. All correlations are positive (ρ = 0.4105–0.7682). Blue denotes lower positive similarity, white intermediate and red higher. F. UMAP of integrated data showing the 16 transcriptional clusters (C0–C15) with final annotations. Cluster memberships and UMAP coordinates are shared across panels. Detailed information of representative cluster markers as well as state qualifiers is provided in **Supplementary Table 3**.

Single-nucleus RNA sequencing of the four 104 and 121 NAWM/CDL libraries, after quality-control filtering, yielded the final integrated dataset of 20,207 nuclei, including 6181 nuclei from NAWM conditions and 14,026 from CDL conditions (**Supplementary Table 2**). UMAP visualization showed no global segregation of recovered nuclei by stiffness (**Fig. 3B**), indicating that no unique cell population emerged in CDL conditions. Clustering was therefore performed on the integrated dataset without stratification by stiffness allowing transcriptionally distinct populations to be identified. The dataset resolved 16 transcriptionally defined clusters (C0–C15) **(Fig. 3C).**

To assign biological identities to these clusters, we applied a multi-layer annotation strategy that integrated canonical marker expression, lineage-specific gene programs, and cell-cycle context Rather than relying on single markers, cluster identities were defined based on consistent enrichment of lineage-associated gene panels and supported by module scoring at the single-nucleus level. (**Fig 3D, Fig S2**) This approach led to identification of oligodendrocyte-lineage, astrocyte-associated, progenitor-like, cycling, and neuronal populations within the cultures (**Fig. 3F**). Of relevance to our subsequent analyses, the identity of committed oligodendrocyte precursor population (COP; C0) was supported by expression of PDGFRA, PTPRZ1, OLIG1/2, and SOX10. OPC1 (C4) retained an oligodendrocyte progenitor program, including PDGFRA, PTPRZ1, and SOX10, together with a strong proliferative signature marked by MKI67, TOP2A, and CENPF. OPC2 (C5) represented an earlier, more strongly cycling oligodendroglial progenitor population characterized by ASCL1, OLIG1/2, SOX10, and NKX2-2, together with mitotic genes including UBE2C and CDC20. Among astrocyte-associated populations, Astrocyte1 (C2) showed canonical astrocyte markers including GFAP, AQP4, SLC1A2, and SLC1A3. Astrocyte progenitor 1 (C1) expressed astroglial/progenitor markers together with an ECM-remodeling program, including GJA1, VIM, FN1, and COL1A1, whereas Astrocyte2 (reactive/stressed; C10) showed astroglial/progenitor markers such as GJA1, SLC1A3, HES1, and NES, together with stress-associated genes including DDIT3, HSPA5, and XBP1. Lineage assignments inferred from marker expression and module-score programs were broadly consistent with independent comparison to published human white-matter cell-type signatures (**Fig. 3E),** providing orthogonal support for the major oligodendrocyte-, astrocyte-, and neuronal-associated populations. Complete cluster annotations, representative marker genes, and state qualifiers are provided in **Supplementary Table 3.**

### Chronic lesion-like stiffness induces donor-consistent shifts in glial cell composition

Although increased stiffness did not result in global transcriptional segregation (**Fig. 3B**), we next asked whether it altered the relative abundance of specific glial populations. Analysis of cluster composition revealed that CDL-like stiffness induces reproducible changes in cell-type proportions across both donors. Applying a stringent threshold (≥30% change in both donors with concordant directionality, we identified a subset of oligodendrocyte lineage (C5) and astrocyte-associated clusters (C1 and C10) that consistently shifted under stiff conditions **(Fig 4A).** Specifically **(Fig 4B)**, CDL conditions were associated with an increase (40 to 116%) in relative abundance of astrocyte-related populations in CDL compared to NAWM (C1_104: 10.9% in NAWM to 16.9% in CDL; C1_121: 8.1% in NAWM to 17.6% in CDL; C10_104: 2.1% in NAWM to 3.8% in CDL; C10_121: 3.0% in NAWM to 4.1% in CDL). By contrast **(Fig 4B)**, a 32% decrease in OPC-like state was observed in both donors (C5_104: 7.3% in NAWM to 4.9% in CDL; C5_121: 8.2% in NAWM to 5.6% in CDL). These results indicate that stiffness does not uniformly affect all cell populations but instead selectively changes the relative abundant of specific glial populations in a donor-consistent manner.

**Figure 4.**
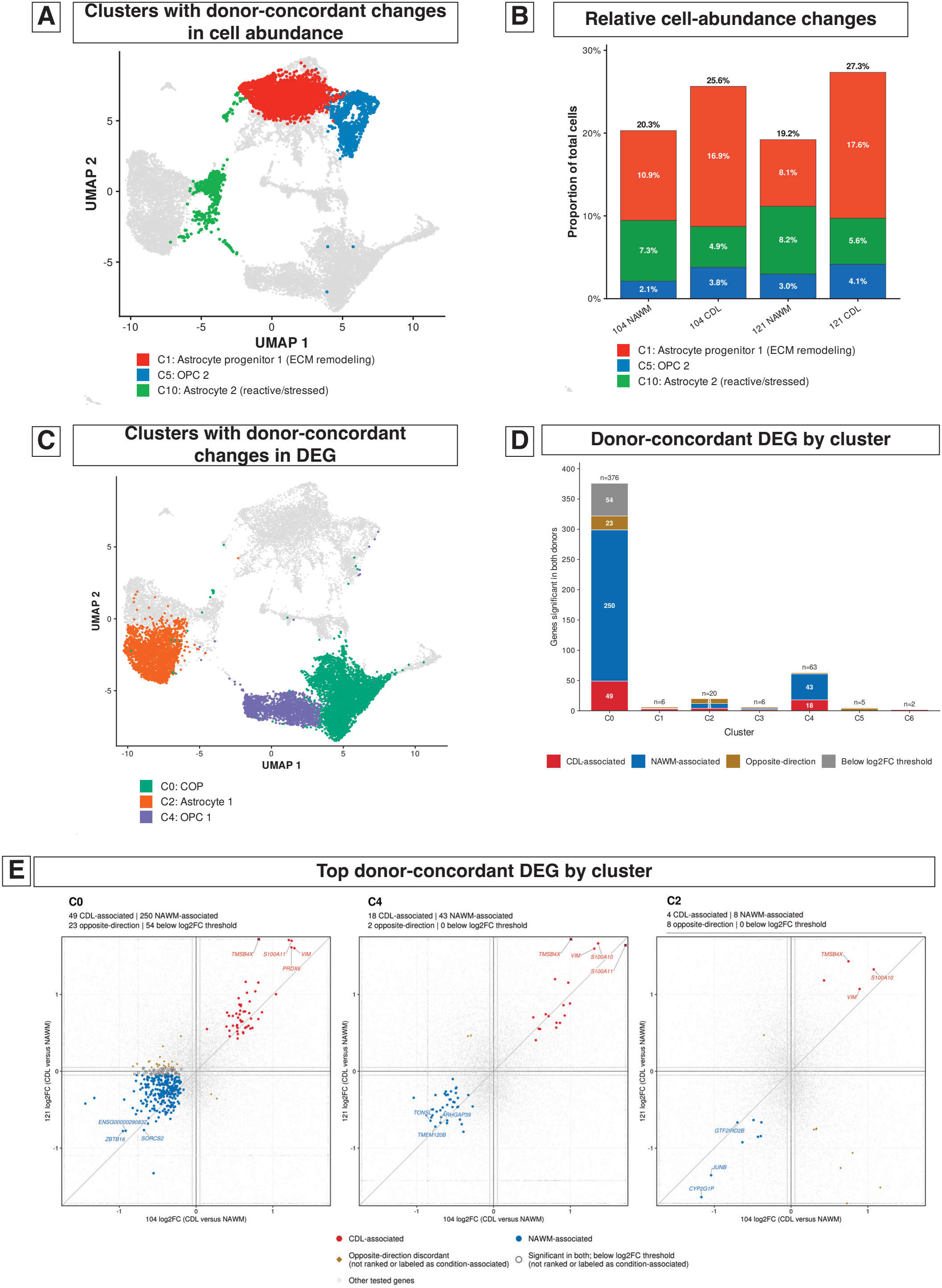
Increased matrix stiffness induces donor-concordant shifts in glial population composition and transcriptional state. **A.** UMAP highlighting three clusters: astrocyte progenitor with an ECM/contractile program (C1), cycling OPC (C5) and astrocytes with a stress/reactive program (C10); showing significant and concordant changes in cell composition (≥ 30% change in magnitude in both donors, same change in direction). **B.** Relative proportions of C1, C5 and C10 across the four experimental conditions, showing increased representation of astrocyte-associated population (C1, C10) and reduced representation of cycling OPC (C5) under CDL conditions. **C.** UMAP highlighting 3 clusters: committed oligodendrocyte precursors (COP, C0), OPC1 (C4) and astrocytes (C2); showing significant donor-concordant changes in differentially expressed genes (DEG). **D.** Number of strict donor-concordant DEG within each cluster for all conditions tested (CDL vs. NAWM). Only genes with statistically significant changes were. The total number of upregulated (red) and downregulated (blue) genes in both donors as well as genes that showed discordant changes (purple) across donors are indicated. Genes in grey did not reach the log2FC threshold. **E** Donor-specific log2FC for C0, C4, and C2, with HC_104 on the x-axis and HC_121 on the y-axis. Red and blue denote strict CDL-associated and NAWM-associated genes respectively; ochre denotes genes with opposite directionality changes across donors; open symbols denote jointly significant genes below the fold-change threshold; light gray denotes other tested genes. Labels identify the three strongest strict genes per direction ranked by the smaller absolute donor fold change, together with strict genes outside the displayed limits. Boundary × symbols mark strict off-scale genes.

### Stiffness induces donor-concordant transcriptional responses in selected glial populations

To determine whether stiffness also alters transcriptional programs within defined cell populations, we performed differential gene expression analysis within each cluster, comparing CDL and NAWM conditions. Before stringent significance and concordance filtering, opposite-direction effects between donors were common across clusters and, in all clusters, represented the largest directional category among tested genes (**Supplementary Fig. S3**), highlighting substantial donor-dependent variability in the transcriptional response to stiffness. We therefore applied a strict donor-concordant framework that prioritized genes that displayed significant changes in expression and consistent directionality change in both donors. This analysis identified three clusters: COP (C0), OPC1 (C4), and Astrocyte1 (C2) with robust stiffness-associated transcriptional effect (**Fig. 4C**).

We identified a total of 376 genes in C0 (COP): 250 were upregulated in NAWM, 49 in CDL, 23 were direction-discordant, and 54 fell below the log2FC threshold. In C4 (OPC1), 63 genes were identified: 43 upregulated in NAWM; 18 in CDL-associated and 2 genes were direction-discordant. Finally, in C2 (Astrocyte 1), 20 genes were identified, 8 were upregulated in NAWM, 4 in CDL and 8 were direction-discordant (**Fig. 4D**). Thus, the strict directionally concordant sets comprised 299 genes in COP, 61 genes in OPC 1, and 12 genes in Astrocyte 1.

Cross-donor comparison of gene-level effect sizes confirmed that the retained concordant genes changed in the same direction in both 104 and 121 (**Fig. 4E**). Genes classified as CDL-associated showed positive CDL-versus-NAWM log2 fold changes in both donors, whereas NAWM-associated genes showed negative log2 fold changes in both donors. C0 (COP) exhibited the largest donor-concordant transcriptional response, followed by C4 (OPC 1), whereas C2 (Astrocyte 1 contained a smaller concordant gene set and a comparatively greater contribution from direction-discordant genes. The agreement in effect direction across donors supports the use of these concordant gene sets for subsequent pathway analysis. Notably, clusters exhibiting transcriptional changes (COP, OPC1 and Astrocyte1) did not overlap with those showing compositional shifts (Astrocyte progenitor 1, Astrocyte2 (reactive/stressed) and OPC 2), suggesting that stiffness independently influences both cell abundance and cell-state-specific transcriptional programs.

### Stiffness is associated with distinct transcriptional programs across glial populations

Over-representation analysis (ORA) of the strict donor-concordant gene sets revealed distinct pathway enrichment patterns between conditions (**Fig. 5A**). Genes upregulated under CDL conditions in oligodendrocyte-lineage populations C0 (COP) and C4 (OPC1) were enriched for translation- and ribosome-associated pathways, (RPL7A, RPS2, RPL13, RPS27A), indicating increased transcriptional support for protein synthesis. By contrast, genes downregulated in CDL conditions (NAWM-up) were associated with trafficking pathways including Golgi and endosomal transport, as well as Rho GTPase, SMAD, and Wnt signaling (RAB11FIP3, ARFGEF2, ARHGAP39, MYO9B, TIAM1, RASA3, BMP7 and SKI). All these pathways have been implicated in regulated oligodendrocyte differentiation^61^. Despite the fact that some pathway level terms did not reach the significance threshold and are therefore interpreted as candidate biological programs rather than statistically significant pathway enrichment, examples of representative genes for these pathways showed concordant expression patterns across conditions in both donors, providing gene-level context for the observed enrichment **(Fig. 5B and Supplementary Fig. S4).**

**Figure 5.**
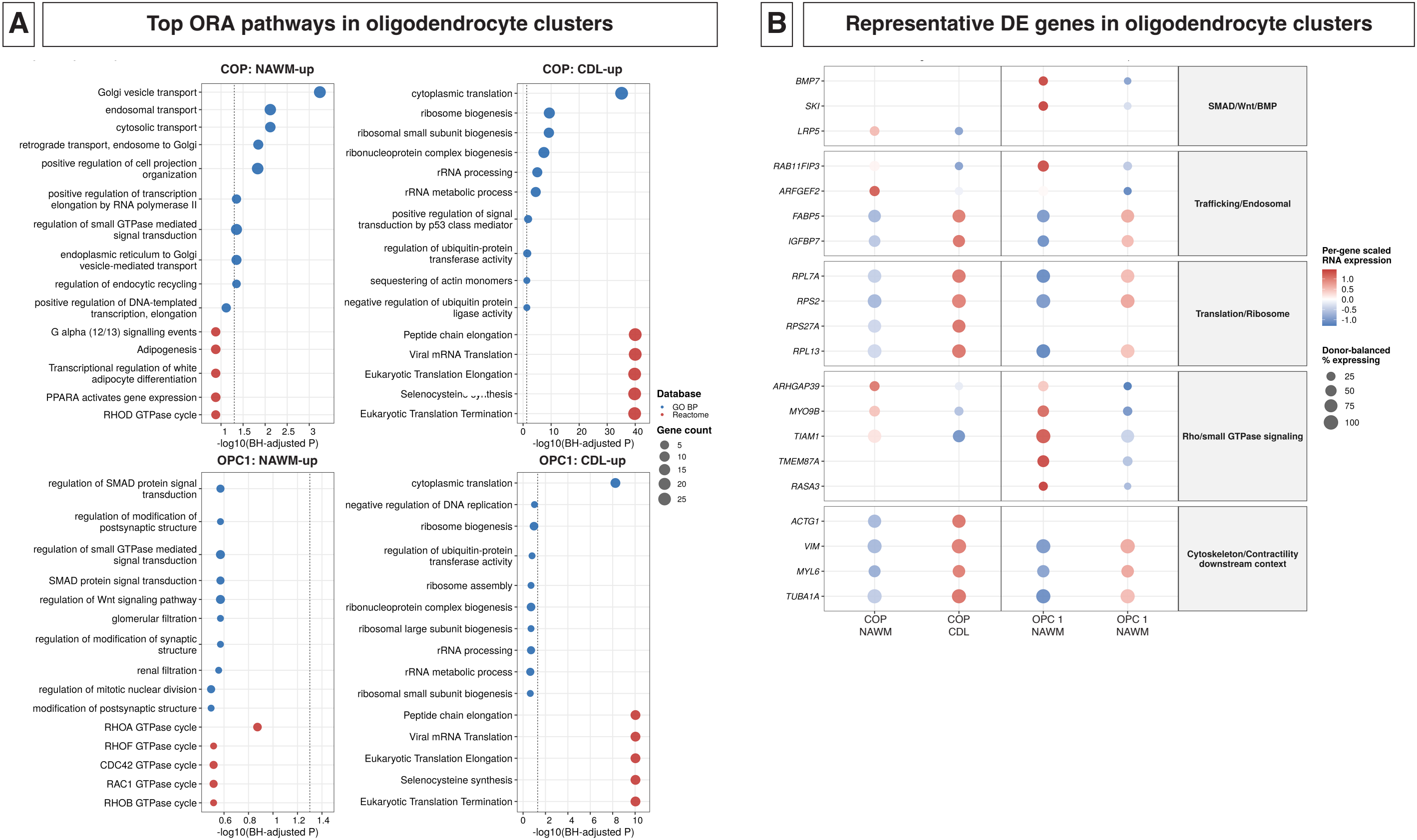
Over-representation analysis (ORA) of differentially expressed genes in selected clusters. **A.** ORA pathways from strict donor-concordant DE gene sets for COP (C0) and OPC1 (C4). The top 10 GO Biological Process (blue) and 5 Reactome (red) terms are shown for each gene set. Dot size indicates the number of overlapping genes. The x-axis shows −log₁₀(BH-adjusted P). Dashed lines mark adjusted P = 0.05 (X=1.301030). **B.** Representative genes with consistent expression changes in both donors in the COP (C0) and OPC1 (C4) clusters. Red indicates higher and blue lower per-gene scaled RNA expression; dot size shows the percentage of nuclei expressing each gene. Both measures were averaged with equal donor weight. Blank gene–cluster combinations indicate exclusion by the evidence filter (**see also Fig. S3**).

The prominent translation/ribosome enrichment in COP and OPC1 prompted further examination of oligodendrocyte maturation-related transcriptional programs. The percentage of nuclei expressing myelin-associated markers was significantly reduced under CDL stiffness in both populations and donors **(Fig. 6A),** consistent with the trend toward reduced OL differentiation observed by immunocytochemistry **(Fig. 2).** Despite this reduction, marker-positive nuclei exhibited significantly higher normalized expression of myelin-associated transcripts under CDL conditions. Examination of individual myelin-associated markers revealed that changes in transcript detection and expression differed among the constituent genes **(Supplementary Fig. S6A)**. Together, these findings suggest that molecular programs supporting OL differentiation remain engaged despite decreased representation under CDL stiffness.

**Figure 6.**
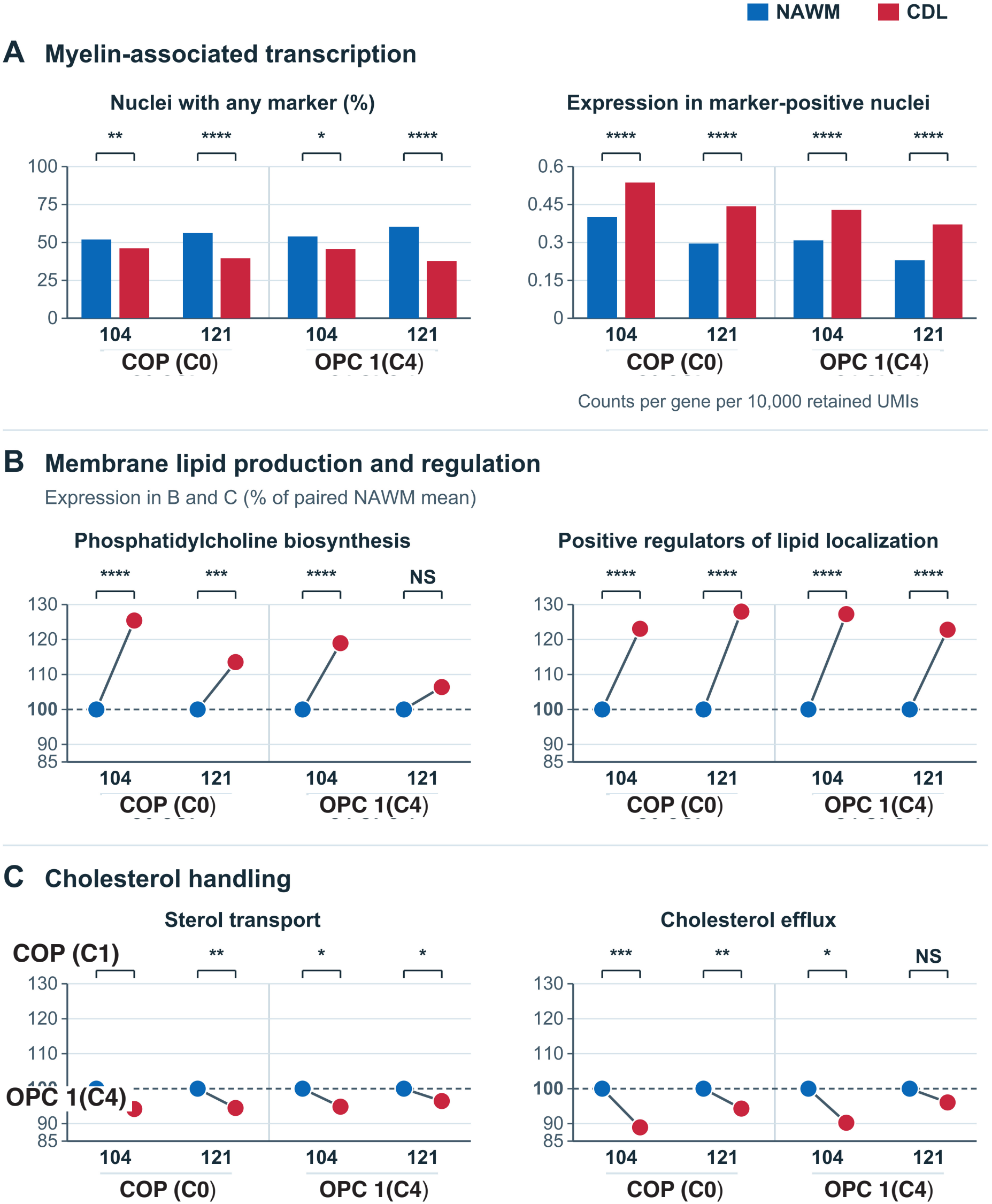
Increased substrate stiffness is associated with divergent maturation cholesterol transport transcriptional programs in oligodendrocyte-lineage populations. A. Percentage of nuclei expressing at least one of eight myelin-associated markers (left) and mean normalized expression of the eight markers among marker-positive nuclei (right; counts per gene per 10,000 retained UMIs). B. Mean normalized expression of genes associated with phosphatidylcholine biosynthesis (13 genes) and positive regulation of lipid localization (16 genes). C. Mean normalized expression of genes associated with sterol transport (35 genes) and cholesterol efflux (12 genes). Lipid-program expression is relative to the matched NAWM mean (100%; dashed line). Gene memberships are listed in **Supplementary Table S4.** C0 (COP) and C4 (OPC1) are shown separately for donors 104 and 121. Blue, NAWM; red, CDL. Fisher’s exact test (detection) or Wilcoxon rank-sum test (expression), with Benjamini–Hochberg correction. NS, not significant; adjusted P < *0.05, **0.01, *** 0.001 and ****0.0001.

Given the importance of membrane lipid production during OL differentiation, we further examined transcriptional programs associated with lipid metabolism. Broader lipid-associated programs exhibited variable responses across donors, prompting examination of more specific functional programs **(Supplementary Fig. S7A).** Among the most concordant programs, those associated with phosphatidylcholine biosynthesis and positive regulation of lipid localization exhibited increased mean expression under CDL stiffness in both populations and donors **(Fig. 6B)**. In contrast, expression of genes associated with sterol transport and cholesterol efflux was consistently lower **(Fig. 6C)**. Together with the translation- and trafficking-associated findings, these results suggest that increased stiffness may disrupt the coordination of transcriptional programs supporting biosynthesis, membrane lipid regulation and intracellular transport during oligodendrocyte differentiation.

An astrocyte cluster (Astrocyte 1; C2) also showed a donor-concordant transcriptional response, albeit smaller. ORA of the 8 downregulated genes under CDL conditions (NAWM-up) found a significant enrichment in immune- and signaling-related terms, including T-cell differentiation/activation and ALK signaling (**Supplementary Fig. S5A**). Several enriched terms shared contributing genes, particularly JUNB and RUNX1, suggesting a focused regulatory response rather than multiple independent immune-related processes. Only four genes, were up regulated in this cluster in CDL conditions, (S100A10, TMSB4X, VIM, ENSG00000255968) which prevented pathway enrichment analyses (**Supplementary Fig. S5B**). Among these, TMSB4X, VIM and S100A10 are associated with actin^62^ and intermediate-filament organization^63^ suggesting cytoskeletal remodeling and reactive astrocytosis^64,65^ in response to increased stiffness.

Collectively, these findings demonstrate distinct transcriptional responses to increased stiffness across oligodendrocyte-lineage and astrocyte populations. In oligodendrocyte precursors, increased stiffness may disrupt the coordination between biosynthesis and intracellular transport required for OL differentiation, while astrocyte-associated responses involve changes in immune-signaling and cytoskeletal remodeling.

### Shared gene expression changes in hiPSC-derived glia and MS white matter

To determine whether the transcriptional responses to increased ECM stiffness resemble changes observed in human MS white matter, we compared whole-culture CDL-versus-NAWM expression changes with MS-versus-control whole-tissue transcriptional signatures (**Fig. 7A)**. The equal-weight iPSC signature showed positive correlations with chronic MS lesions from Lerma-Martin et al.^53^ (LM24; Spearman ρ = 0.352, 95% donor-bootstrap interval 0.233–0.369) and MS lesions, including remyelinated tissue, from Macnair et al.^54^ (MAC25; ρ = 0.114, interval −0.024–0.247). A positive correlation was also observed with MS normal-appearing white matter (NAWM) from MAC25 (ρ = 0.178, interval −0.005–0.284). These findings indicate that the stiffness-associated transcriptional response resembles disease-associated expression changes in MS lesions and even extends outside overtly demyelinated regions (NAWM), when compared with non-MS control white matter.

**Figure 7.**
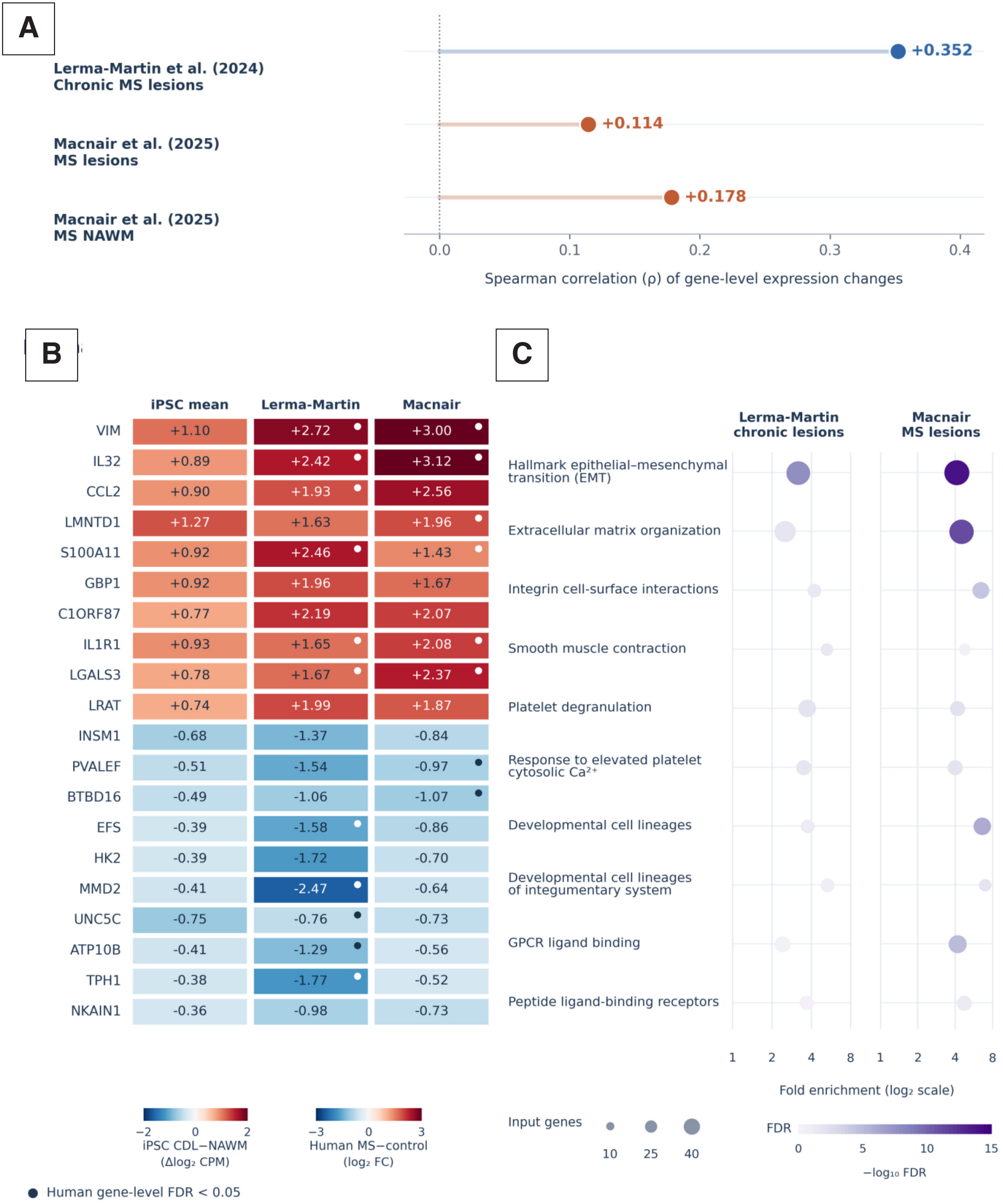
Comparison of human iPSC-glia stiffness-associated transcriptional changes with human MS white matter. **A.** Spearman rank correlations of whole-culture iPSC glia and human white matter gene expression changes. Comparisons were made between stiffness-associated expression changes (CDL minus NAWM) in iPSC-glia, and white matter from MS patients vs. controls from two published datasets (LM24: GSE279180 and MAC25:EGAD00001009169).The iPSC signature is the equal-weight mean of the gene-level effects calculated separately for both donors (HC104 and HC121). Correlations were calculated across 13,318 genes for chronic MS lesions in the LM24 study; and 13,330 MS lesions and 13,371 normal-appearing white matter (NAWM) in the MAC25 study. **B**. Top 10 upregulated and downregulated shared genes. Across both human datasets and the two iPSC lines, 338 concordant candidates were identified (225 upregulated and 113 downregulated). The heatmap shows the iPSC equal weight mean effects (CDL minus NAWM, log₂ counts per million) and human lesion vs. control estimates (log₂ fold changes), with separate color scales. Dots denote human gene-level FDR < 0.05. **C.** Over-representation analysis of genes upregulated in both iPSC lines and the corresponding human lesion dataset. All ten displayed pathways met FDR < 0.05 and had at least three contributing genes in both human comparisons. Point location indicates fold enrichment (log₂ axis), size indicates contributing input-gene count, and color indicates −log₁₀ FDR. The epithelial–mesenchymal transition gene set is from MSigDB Hallmark; the remaining terms are from Reactome.

Further analysis identified 338 shared directional candidate genes with matching expression changes in both iPSC lines and the two human MS lesion cohorts, comprising 225 genes with increased expression and 113 with decreased expression (**Fig. 7B**). Among the highest-ranked increased genes were VIM, IL32, CCL2, S100A11, IL1R1, and LGALS3, whereas decreased genes included INSM1, BTBD16, and MMD2. Pathway enrichment analysis identified ten shared pathways associated with increased gene expression in both lesion comparisons (**Fig. 7C**). Notably, extracellular matrix organization was significantly enriched in both cohorts (LM24: 2.61-fold, FDR = 0.0021; MAC25: 4.77-fold, FDR = 3.10 × 10⁻¹²), with contributing genes including COL5A2, COL6A1, and COL6A2. Other enriched pathways included integrin cell-surface interactions, the Hallmark epithelial–mesenchymal transition gene set, developmental cell-lineage programs, and smooth muscle contraction. These shared transcriptional programs suggest that our stiffness-based model captures aspects of human MS pathology, particularly those associated with ECM remodeling and cell-lineage development.

## DISCUSSION

### Oligodendrocyte lineage responses to ECM stiffness

The primary objective of this study was to determine whether human OL-lineage cells exhibit mechanosensitive behavior comparable to that observed in rodent systems. Our data demonstrate that changes in ECM stiffness elicit a consistent and reproducible response across independent human cell lines in the presence of axon-mimetic substrates, establishing that human glial cells are indeed mechanosensitive. Increased stiffness was associated with a significant reduction in Olig2⁺ (OL-lineage) cells, with additional trends toward reduced O4⁺ (early mature OL) populations, suggesting impaired OL-lineage progression under physiologically relevant conditions (**Fig 2**). While we observed variable, donor-specific mechanical responses in hydrogel-only conditions, consistent with previous reports^26^, the incorporation of axons or axon-mimetic microfibers reduced this variability and revealed a shared and consistent pattern of inhibition of OPC differentiation across all human cell lines tested. These findings suggest that human OPC/OL integrate both mechanical and topological signals and highlight the importance of incorporating physiologically relevant cues when modeling human glial behavior **(Fig. 8B**). Recent studies with rodent OPC cultured on axon-mimics provide a useful point of comparison. Lasli et al. (2026) reported that primary rat OPC/OL cultured on three-dimensional PAA-hydrogel micropillars exhibited a more mature state than cells cultured on flat polyacrylamide hydrogels. Although, our study did not manipulate the mechanical properties of the microfibers themselves but examined how human glia responded to changes in the stiffness of the underlying ECM-like substrate in the presence of axonal cues, both approaches support the broader concept that oligodendrocyte responses to mechanical cues depend on the topological context in which those cues are encountered.

**Figure 8.**
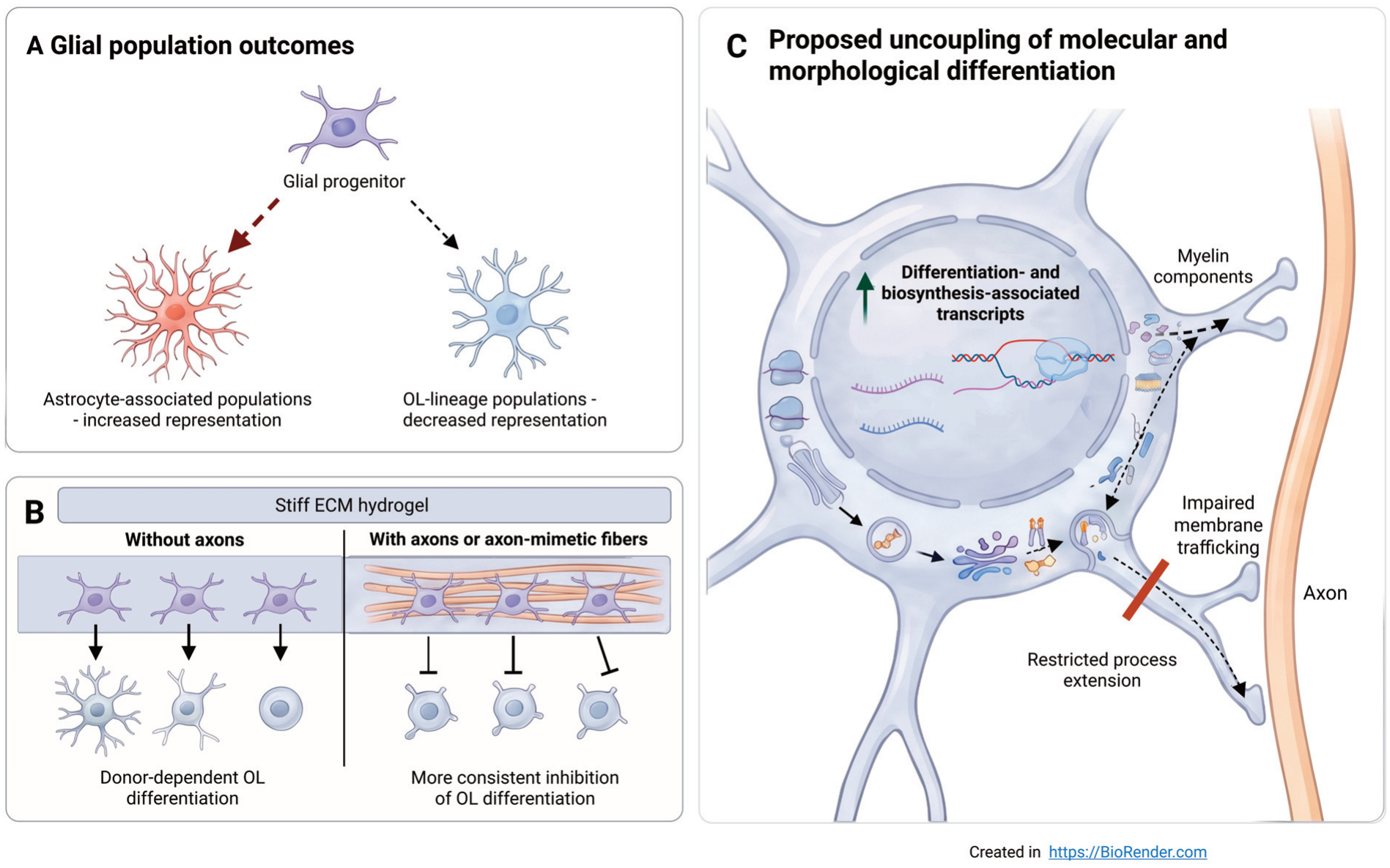
Proposed model of stiffness-mediated regulation of oligodendrocyte differentiation and glial cell states. **A.** Increased ECM stiffness promotes astrocytic differentiation and inhibits oligodendrocyte maturation. **B.** In the absence of axonal cues, oligodendrocyte lineage cells exhibit donor-dependent heterogeneous responses to stiffness, whereas the presence of axonal cues promotes a more uniform and directed inhibitory response of oligodendrocyte differentiation. **C.** Proposed uncoupling of molecular and morphological oligodendrocyte differentiation, whereby impaired cytoskeletal changes and cholesterol membrane trafficking may restrict process extension and myelination despite continued expression of myelin proteins and lipid-associated transcripts.

Interestingly, the donor-dependent responses observed in PAA hydrogel-only cultures may have implications for chronically demyelinated lesions where progressive axonal degeneration has altered the surrounding tissue architecture. As axonal structures are lost, surviving glial populations may encounter an environment partially resembling our hydrogel-only conditions, in which responses to increased stiffness were less consistent across donors. Although axon-depleted regions cannot themselves undergo remyelination, donor-dependent glial responses in these regions could potentially influence the regenerative environment of adjacent axon-containing tissue, where remyelination remains possible^66,67^. This raises the possibility that the consequences of altered ECM stiffness depend not only on its magnitude but also on the extent of axonal preservation within the lesion environment.

Single-nucleus RNA sequencing demonstrated that the stiffness-dependent effects reported in this study involve transcriptional changes within existing glial populations rather than the emergence of novel cell populations. Specifically, stiffness-dependent responses were observed at two levels: (i) shifts in the relative abundance of defined glial populations **(Fig. 4A, B)**, and (ii) donor-consistent transcriptional programs within specific clusters (**Fig. 4C, D**). Notably, oligodendrocyte lineage clusters under CDL conditions exhibited increased expression of translation- and ribosome-associated genes, alongside reduced expression of genes associated with intracellular trafficking and signaling pathways implicated in regulated OL differentiation, including Rho GTPase, SMAD, and Wnt signaling^61^ (**Fig. 5**). Although we were able to identify a mature oligodendrocyte (MOL) cluster (C11) expressing markers of differentiation (MOG, MAG, MBP and PLP1), the strongest donor-concordant transcriptional responses occurred in precursor/progenitor states (COP/OPC) suggesting that these early OL-lineage cells are the ones primarily responding to mechanical signaling.

Despite the reduced percentage of nuclei expressing myelin-associated markers under CDL stiffness, their increased expression among marker-positive nuclei suggests that molecular differentiation programs remain engaged even under conditions that are less permissive for OL development **(Fig. 6A)**. Similarly, the increased expression of genes associated with phosphatidylcholine biosynthesis and positive regulation of lipid localization suggests continued transcriptional support for membrane production and lipid regulation. In contrast, reduced expression of genes associated with sterol transport and cholesterol efflux, together with the observed changes in vesicular trafficking-associated genes, raises the possibility that the subsequent handling and distribution of membrane components may be compromised **(Fig. 5 and 6).** Given the importance of lipid and cholesterol metabolism in oligodendrocyte differentiation and myelin formation^68–70^, these contrasting responses raise the possibility that increased stiffness interferes with the coordination of cellular processes required for successful OL differentiation.

Previous work from our laboratory using rodent OL-lineage cells has demonstrated that morphological differentiation and myelin protein expression can be independently regulated through mechanisms involving Rho GTPase signaling and nonmuscle myosin II (NMII)^71^. Furthermore, we demonstrated that inhibition of NMII-mediated contractility can rescue oligodendrocyte branching on rigid substrates^19^. Subsequent studies identified distinct functions of NMII isoforms during OL differentiation, with NMIIB involved in the regulation of cortical tension and NMIIC implicated in membrane trafficking and expansion during myelin formation^41^. The importance of vesicular trafficking and exocytosis for CNS membrane expansion and myelin sheath growth in the CNS has been established by *in vitro* and *in vivo* work^72–74^. Together, these studies highlight the importance of coordinating molecular differentiation with cytoskeletal remodeling and membrane trafficking for successful myelination. The shorter processes and irregular O4 membrane staining observed in our cultures under CDL stiffness may reflect impaired coordination of these processes (Figs. 2 and 3A). Alterations in cytoskeletal regulation and intracellular trafficking could restrict the delivery and incorporation of proteins and lipids into extending processes, even when transcriptional programs supporting their production remain engaged. Our findings suggest that a similar uncoupling of molecular and morphological differentiation, as previously demonstrated in rodent OL-lineage cells, may occur in human oligodendrocytes in response to increased ECM stiffness **(Fig. 8C).**

### Astrocyte population and transcriptional responses to mechanical cues

In addition to oligodendrocyte lineage effects, we observed a consistent increase in astrocyte population under CDL stiffness conditions by both immunocytochemistry (**Fig. 2**) and transcriptomic analyses (**Fig. 4)** in hybrid hydrogel/microfiber cultures. Both ADL and CDL conditions promote astrocyte differentiation, with a stronger and more consistent effect in conditions mimicking CDL. Of note, increased stiffness also promoted the enrichment of specific astrocyte populations (C1 and C10) expressing genes involved in ECM remodeling and stress response. Given that the iPSC-derived system used in this study retains the capacity to generate multiple cell lineages, this shift may reflect a stiffness-associated bias in progenitor differentiation toward astrocytic fates at the expense of oligodendrocyte lineage progression (**Fig.8A**). Astrocytes are well-established contributors to extracellular matrix deposition, glial scar formation and remodeling after injury^9,12,63,75,76^, and prior studies have demonstrated that stiffer tissue conditions promote the differentiation of neural progenitors into astrocytes instead of neurons^75^. Together, these observations raise the possibility that changes in ECM stiffness influence not only glial population representation but also the remodeling potential of the resulting cellular environment.

However, population-level changes in astrocyte abundance (C1 and C10) were not directly accompanied by corresponding transcriptional shifts within the same astrocyte clusters. Instead, these responses were observed in a different astrocyte-associated cluster (C2) **(Fig 4),** indicating that astrocytes response to changes in stiffness may involve both population and transcriptional levels. The reduced expression of selected immune-signaling genes in C2 is particularly interesting, as reactive astrocytes can undergo structural and functional changes without necessarily exhibiting increased inflammatory signaling^77^. Although some enriched pathways included T-cell-associated annotations, our in vitro iPSC model lacks immune cell populations. These modest transcriptional changes reflect intrinsic astrocyte programs rather than a true inflammatory response as found in acute demyelinated lesions^14,78^. Finally, although only four genes (S100A10, TMSB4X, VIM, and ENSG00000255968) were consistently upregulated in CDL conditions **(Fig. S5B)**, they provide candidates for investigating cytoskeletal proteins associated with astrocytes in the white matter of progressive MS ^79^.

The distinction between astrocyte population shifts and within-cluster transcriptional changes suggests that ECM stiffness may influence astroglial remodeling through complementary mechanisms. Increased representation of the ECM-associated astrocyte progenitor population (C1) could favor an environment with greater matrix-remodeling potential, while the transcriptional response in astrocyte 1 (C2) suggests additional changes in cellular regulation. Importantly, previous studies demonstrated that ECM accumulation and astrogliosis are associated with increased stiffness in chronically demyelinated lesions^14^, while persistent astrocyte-derived fibronectin aggregates can inhibit oligodendrocyte differentiation and remyelination ^80^. Together, these findings support a potential positive feedback mechanism in which increased ECM stiffness favors astrocyte populations with greater ECM remodeling potential, which could subsequently promote further matrix deposition and tissue stiffening. Such a reinforcing process could sustain an unfavorable environment for oligodendrocyte differentiation, providing a possible link between increased astrocyte populations to the impaired oligodendrocyte development observed under CDL conditions.

### Relevance to MS pathology and comparison with human MS models

The comparison with human MS white matter provides further support for the disease relevance of our biomimetic model. The stiffness-associated transcriptional response showed the strongest correspondence with chronic MS lesions described in Lerma-Martin, alongside positive correlations with MS lesions and normal-appearing white matter (NAWM) in Macnair et al. (2025). The correspondence with MS NAWM is particularly interesting because Macnair et al. demonstrated that these regions exhibit disease-associated transcriptional changes compared with non-MS control white matter, despite the absence of overt demyelination. Furthermore, the shared directional genes and enrichment of ECM organization, integrin-associated, and developmental cell-lineage programs suggest that our stiffness-based model captures aspects of tissue remodeling observed in human MS pathology. These transcriptional similarities complement our findings of increased ECM-remodeling astrocyte-associated populations and altered oligodendrocyte-lineage development, supporting the possibility that pathological ECM stiffness contributes to an environment less favorable for oligodendrocyte differentiation and remyelination^10,14^.

Recent studies by Clayton et al.^31^ provide a complementary perspective on oligodendrocyte maturation in MS patients. They reported reduced numbers of mature oligodendrocytes (O4⁺/MBP⁺) in PPMS patient-derived iPSC cultures despite preservation of the overall OLIG2⁺ population. In contrast, our healthy donor-derived cultures exhibited reduced OLIG2⁺ cell representation, accompanied by a decreased trend in the proportion of cell expressing O4 in CDL conditions. Thus, both studies identify conditions associated with impaired oligodendrocyte-lineage development. While Clayton et al. findings focused on intrinsic disease-associated features in patient-derived glia, our study demonstrates that an altered extracellular mechanical environment can influence oligodendrocyte development even in cells derived from healthy individuals. Together, these findings raise the possibility that intrinsic disease-associated factors and pathological tissue mechanics represent complementary influences on oligodendrocyte development. Future studies combining MS patient-derived glia with our biomimetic substrates could determine how these factors interact to influence oligodendrocyte differentiation and remyelination.

### Heterogeneity of human mechanosensing responses

Despite the more consistent phenotypic response observed in the presence of axons or axons-mimics, donor-specific variability remained a prominent feature of the transcriptomic response to stiffness. Prior to stringent filtering, a substantial proportion of genes exhibited discordant directionality changes between donors (**Fig S3**), indicating that the transcriptional response to mechanical cues is not uniform across human iPSC lines. Such variability is consistent with previous studies demonstrating genetic and nongenetic contributions to differences in human iPSC gene expression and differentiation potential^81,82^. Notably, application of strict donor-aware criteria revealed reproducible and robust stiffness-associated changes that likely represent core mechanosensitive pathways. The enrichment of small-GTPase-associated regulatory processes provides a possible connection to previously demonstrated roles for ROCK–NMII-dependent signaling for oligodendrocyte morphological differentiation and mechanosensitivity^19,71^. Thus, rather than obscuring the biological effect, the variability helped distinguish donor-specific responses from conserved mechanosensitive programs across different genetic backgrounds. This variability may, in turn, contribute to the heterogeneous clinical presentation of MS and the variable efficacy of pro-remyelinating therapies across patients^83,84^.

Our findings also highlight important species-specific differences in the mechanical response of rodent and human glia cells. In rodent systems, inhibition of rodent OPC/OL differentiation in response to increased ECM stiffness in hydrogel only substrates have been reported by several studies (reviewed in^85^), whereas human glial response appears more variable and context-dependent (this study and ^26^). Given that myelin repair in humans takes substantially longer than in rodents^86^, progressive ECM deposition, and tissue stiffening in CDL may create an environment in which repair cannot keep pace with accumulated/ongoing damage. Additionally, the loss of axons may also contribute to the variability of OPC response to ECM stiffness. Although axonal loss is observed in both acute and chronic MS lesions^87–89^, our findings raise the possibility that even when axons are preserved, the stiffer environment of chronically demyelinated lesions may be less permissive for oligodendrocyte differentiation and later remyelination than softer lesion environments. This might offer an explanation to the differences in patients’ response to experimental pro-myelinating drugs and their low efficacy in clinical trials compared to the rodent data. Thus, cell-based therapies for remyelination should consider the mechanical environment into which cells are transplanted, as even healthy OPC/OL may fail to differentiate in chronically damaged/stiffened tissue. Importantly, pro-myelinating compounds might be ineffective in this context. Further studies that directly assess how increased stiffness affects the differentiation of iPSC-derived glia from MS patients treated with these compounds are warranted.

### Limitations and Future Studies

Several limitations of this study should be acknowledged. First, our studies utilize iPSC-derived cells from healthy individuals rather than MS patients; future studies will extend this work to include patient-derived iPSCs, to determine how intrinsic donor-specific factors (genetics/epigenetics) as well as disease type or stage might influence mechanical responses. Second, the current 3-week culture period required for differentiation of human iPSC-derived glia may not reflect long-term adaptive responses to mechanical cues. Although extended culture platforms are feasible and actively being pursued, maintaining stable substrate stiffness over prolonged timeframes remains a technical challenge. Third, although our transcriptomic analyses provide insight into stiffness-associated gene expression changes, they capture a single time point and do not resolve the temporal dynamics of mechanosensitive responses. Future studies incorporating longitudinal sampling or trajectory-based approaches will be required to determine whether these transcriptional states represent transient adaptations or stable lineage commitments. Future platform optimization will be required to determine whether cells exhibit adaptive remodeling or altered mechanosensitive behavior in response to sustained exposure to stiff ECM.

The snRNA-seq analysis was limited to two donor-derived cell lines, and the nuclei isolation procedure may have underrepresented more differentiated oligodendrocyte-lineage populations that remained closely associated with the hydrogel or axon-mimetic structures during nuclei purification. Statistical comparisons at the nucleus level do not substitute for independent donor-level biological replication. Differences in RNA recovery and transcript detection between stiffness conditions also influenced the myelin-associated transcriptional measurements, limiting their interpretation as direct indicators of differentiation status (Supplementary Fig. S6B). Furthermore, although our transcriptomic analysis identified changes in genes associated with lipid metabolism, membrane trafficking, and ECM remodeling, the corresponding protein abundance, lipid production, intracellular lipid transport, and extracellular products were not directly measured. Similarly, enrichment of genes associated with signaling pathways does not establish whether these pathways are activated or inhibited. Future studies incorporating protein-and lipid-level measurements, functional assays, and direct assessments of signaling activity will be needed to determine the biological consequences of these transcriptional changes.

Mechanistically speaking, several questions remain unanswered: What molecular mechanisms underlie the differential mechanosensitive responses across donors, and how does the presence of axons unify these responses? Which specific mechanotransduction pathways mediate the stiffness-dependent lineage decisions between oligodendrocyte and astrocyte fates? Can pharmacological or genetic manipulation of mechanosensing pathways rescue oligodendrocyte differentiation in stiff environments? Do patient-derived iPSCs show altered mechanosensitivity compared to healthy controls? Further studies could specifically investigate the involvement of RhoA–ROCK–NMII signaling, determine whether increased ECM stiffness disrupts the coordination of membrane lipid production, intracellular trafficking and morphological differentiation, and test whether increased representation of ECM-associated astrocytes promotes further matrix deposition and tissue stiffening. Future experiments could also further standardize the biomimetic platform by incorporating axon-mimetic microfibers onto mechanically tunable substrates with consistent polymer composition and surface functionalization across stiffness conditions. Such optimization would facilitate more direct comparisons of mechanical responses while minimizing additional influences from substrate chemistry and cell adhesion.

In conclusion, this study provides a novel and comprehensive analysis of human glia mechanical responses in physiologically relevant (health vs. disease) contexts. Critically, we demonstrate that axonal networks are essential for consistent stiffness-dependent inhibition of oligodendrocyte-lineage development across human cell lines tested. Our findings further suggest that increased ECM stiffness may alter glial population composition and disrupt the coordination transcriptional programs associated with oligodendrocyte differentiation and subsequent maturation (**Fig. 8**). Our study also highlights the differences between rodent and human glia responses, which must be considered when translating data from pre-clinical animal models. Although our biomimetic platform does not fully capture the complex cellular and biochemical composition of demyelinated lesions, these findings provide a framework for investigating how extracellular mechanics may contribute to remyelination failure and for developing strategies to improve CNS myelin repair. These insights are directly relevant to optimizing cell-based therapies and developing new strategies to promote CNS regeneration after injury.

