## Supplementary Material and Methods for "Increased stiffness alters human glial differentiation and gene expression in a hybrid ECM-axon biomimetic model of chronic demyelination"

**Table S1. Media formulations for hiPSC-iPSC glia differentiation protocol (Douvaras & Fossati 2015).**

| Medium | Reagent | Final concentration | Catalog number |
|---|---|---|---|
| Basal medium | DMEM/F12 | — | Life Technologies, 11320-082 |
| | GlutaMAX | 1X | Life Technologies, 35050-079 |
| | NEAA | 1X | Life Technologies, 11140-050 |
| | 2-mercaptoethanol | 1X | Life Technologies, 21985-023 |
| | Penicillin–streptomycin | 1X | Life Technologies, 15070-063 |
| Neural induction medium | mTeSR1 basal medium | — | StemCell Technologies, 05850 |
| | SB431542 | 250 nM | Stemgent, 04-0010 |
| | LDN193189 | 100 nM | Stemgent, 04-0074 |
| N2 medium | Basal medium | — | — |
| | N2 supplement (100X) | 1X | Life Technologies, 17502-048 |
| | Retinoic acid (RA) | added fresh | Sigma-Aldrich, R2625 |
| | SAG | added fresh | EMD Millipore, 566660 |
| N2B27 medium | Basal medium | — | — |
| | N2 supplement (100X) | 1X | Life Technologies, 17502-048 |
| | B27 supplement (50X) | 1X | Life Technologies, 12587-010 |
| | Insulin | 25 μg/mL | Sigma-Aldrich, 19278 |
| PDGF medium | Basal medium | — | — |
| | N2 supplement (100X) | 1X | Life Technologies, 17502-048 |
| | B27 supplement (50X) | 1X | Life Technologies, 12587-010 |
| | PDGF-AA | 10 ng/mL | R&D Systems, 221-AA-050 |
| | IGF-1 | 10 ng/mL | R&D Systems, 291-G1-200 |
| | HGF | 5 ng/mL | R&D Systems, 294-HG-025 |
| | NT3 | 10 ng/mL | EMD Millipore, GF031 |
| | T3 | 60 ng/mL | Sigma-Aldrich, T2877 |
| | Biotin | 100 ng/mL | Sigma-Aldrich, 4639 |
| | cAMP | 1 μM | Sigma-Aldrich, D0260 |
| | Insulin | 25 μg/mL | Sigma-Aldrich, 19278 |
| Glial medium | Basal medium | — | — |
| | N2 supplement (100X) | 1X | Life Technologies, 17502-048 |
| | B27 supplement (50X) | 1X | Life Technologies, 12587-010 |
| | HEPES | 10 mM | Sigma-Aldrich, H4034 |
| | T3 | 60 ng/mL | Sigma-Aldrich, T2877 |
| | Biotin | 100 ng/mL | Sigma-Aldrich, 4639 |
| | cAMP | 1 μM | Sigma-Aldrich, D0260 |
| | Insulin | 25 μg/mL | Sigma-Aldrich, 19278 |
| | Ascorbic acid | 20 μg/mL | Sigma-Aldrich, A4403 |

**Table S2. Sample-level snRNA-seq nucleus recovery and quality-control metrics.**

| Sample | Cell Ranger-called nuclei | Post-QC nuclei | Retained (%) | Median genes/nucleus | Median UMIs/nucleus |
|---|---|---|---|---|---|
| 104_NAWM | 4,921 | 4,458 | 90.6% | 3,075 | 6,428 |
| 104_CDL | 8,056 | 7,853 | 97.5% | 2,140 | 3,839 |
| 121_NAWM | 1,992 | 1,723 | 86.5% | 3,265 | 8,056 |
| 121_CDL | 6,569 | 6,173 | 94.0% | 1,976 | 3,527 |
| **Total** | **21,538** | **20,207** | **93.8%** | — | — |

**Table S3. Cluster markers and state register.**

| Cluster | Final identity | Nuclei | Representative markers | State / qualifier |
| --- | --- | --- | --- | --- |
| C0 | COP | 4089 | PDGFRA, PTPRZ1, OLIG1, OLIG2, SOX10, MYRFL | Early OL-lineage; predominantly non-cycling |
| C1 | Astrocyte progenitor 1 (ECM remodeling) | 3041 | COL1A1, VIM, GJA1, FN1, SPARC, GFAP, FABP7, NES | ECM-remodeling and contractility-associated |
| C2 | Astrocyte 1 | 2530 | GFAP, AQP4, SLC1A2, SLC1A3, RFX4, HES1 | Differentiated/homeostatic astroglial |
| C3 | Astrocyte progenitor 2 | 2218 | SLC1A2, AQP4, SLC1A3, GFAP, PAX6, GLI3, HES1, CFAP54 | Progenitor-like astroglial |
| C4 | OPC 1 | 1971 | TOP2A, MKI67, CENPF, CDK1, CCNB1, PDGFRA, PTPRZ1, SOX10 | Proliferative; strong S/G2-M program |
| C5 | OPC 2 | 1197 | UBE2C, CDC20, TOP2A, MKI67, ASCL1, OLIG1, OLIG2, SOX10, NKX2-2 | Very strong mitotic/G2-M; stress-response-enriched |
| C6 | Neurons 1 | 895 | MYT1L, RBFOX3, ELAVL4, STMN2, SNAP25, SYT1, DCX, SLC17A6 | Immature-to-maturing neuronal |
| C7 | Unresolved glia progenitors | 789 | APOE, GJA1, CLU, VIM | Mixed neural/OL-associated; donor-limited |
| C8 | OPC 3 | 766 | DLL1, MKI67, CENPF, TOP2A, CCNB1, PDGFRA, PTPRZ1 | Partially cycling; early progenitor |
| C9 | Early neural progenitors | 752 | TAGLN, MYL9, TPM2, ACTA2, CAV1, GNG11, HOPX, FABP7 | Contractile/perivascular-like and ECM-remodeling program with neural/glial mixture |
| C10 | Astrocyte 2 (reactive/stressed) | 700 | GJA1, HSPA5, XBP1, VEGFA | Stress/reactive-hypoxic overlay |
| C11 | MOL | 509 | MOG, BCAS1, MAG, MBP, PLP1, CLDN11, MYRF, GPR17 | Maturing-to-myelinating oligodendrocyte |
| C12 | Neurons 2 | 344 | TRH, TAC1, STMN2, SCG2, TUBB3, ELAVL4, DCX, SNAP25 | Immature, neuropeptide-expressing neuronal |
| C13 | Neurons 3 | 155 | TPH2, GATA3, LMX1B, DDC, SLC18A2, GCH1, RBFOX3, SNAP25 | Maturing serotonergic neuronal |
| C14 | Astrocyte 3 (atypical/immature) | 134 | SLC1A3, HES1, TDO2, CFAP47, DNAI1, DNAH5, HYDIN, RFX4 | Less-mature/atypical; low-count |
| C15 | Early neuron-like progenitors (RELN+) | 117 | RELN, CNTNAP2, MYT1L, PCSK1, NRXN1, STMN2 | RELN-positive; donor-imbalanced |

**Table S4. Gene memberships for myelin-associated markers and lipid-associated programs.**

| Program and source | Membership counts | Included symbols | Excluded symbols | Reason |
|---|---|---|---|---|
| Myelin-associated markers<br>Literature-based marker panel | 10 specified; 8 measured | CLDN11, CNP, MAG, MBP, MOG, MYRF, PLP1, UGT8 | MOBP, OPALIN | Markers unavailable; no OL-support filter applied. |
| Phosphatidylcholine biosynthesis<br>GO:0006656 | 27 curated; 13 OL-supported and measured | ABHD3, CAPN2, CEPT1, CHKA, FABP5, GPAT4, MFSD2A, PCYT1A, PCYT1B, PEMT, SLC44A1, SLC44A2, SLC44A5 | See repository provenance. | OL support and RNA availability; no directional or overlap exclusions. |
| Positive regulators of lipid localization<br>GO:1905952 → GO:1905954 | 185 parent; 51 OL-supported and measured; 34 positive; 28 positive-only; 16 retained | ACSL1, ATP8A1, C3, DBI, EHD1, GALR1, LPL, MIF, P2RX4, P2RX7, PLA2G4A, PLIN3, SPP1, TMF1, TRIAP1, XRCC4 | Dual (6): ABCA1, ABCG1, APOE, NR1H2, PPARG, SREBF2<br>Sterol overlap (12): ABCA5, ABCA8, COMMD1, EEPD1, LDLRAP1, LRP1, MSR1, NFKB1, PTCH1, RXRA, SCP2, SIRT1 | Exclude dual regulators and sterol overlap; other strata listed below. |
| Sterol transport<br>GO:0015918 | 136 curated; 47 OL-supported and measured; 35 retained | ABCA1, ABCA2, ABCG1, APOE, ARL8B, CFTR, COMT, GRAMD1A, GRAMD1C, LDLR, LIPA, LIPC, NFKBIA, NPC1, NR1H2, OSBPL1A, OSBPL2, OSBPL5, OSBPL7, OSBPL9, PIP4K2A, PPARG, SEC24A, SERAC1, SOAT1, SPG11, SREBF2, STARD3, TPCN2, TSPO, VAPB, VPS4A, VPS4B, VPS52, VPS54 | ABCA5, ABCA8, COMMD1, EEPD1, LDLRAP1, LRP1, MSR1, NFKB1, PTCH1, RXRA, SCP2, SIRT1 | Exclude overlap with positive-only localization regulators. |
| Cholesterol efflux<br>GO:0033344 | 78 curated; 20 OL-supported and measured; 12 retained | ABCA1, ABCA2, ABCG1, APOE, COMT, LIPA, NPC1, NR1H2, PPARG, SOAT1, SPG11, SREBF2 | ABCA5, ABCA8, EEPD1, LRP1, NFKB1, PTCH1, RXRA, SIRT1 | Exclude overlap with positive-only localization regulators; nested within sterol transport. |

Gene symbols are alphabetical. Lipid annotations use the MSigDB 2025.1.Hs GO Biological Process release. The 76 lipid entries represent 64 unique genes; all 12 efflux genes are nested within the 35-gene sterol set. The directional GO term itself contains 107 symbols in the specified release. The 34/28 counts are intersections with the measured 51-gene parent, not the full GO:1905954 membership. Negative-only (14): ABCA2, ABHD5, ACSL4, AKT1, AKT2, CRY1, FIS1, ITGAV, NFKBIA, PNPLA2, PPARA, PPARD, PTPN11, TSPO. Unspecified (3): SAR1B, SEC24A, SYK. All initial OL-support exclusions, atlas donor/stage evidence and literature records are in the gene-selection provenance in the analysis repository.

### Supplementary Methods

#### S1. Nucleus-level quality control, integration and clustering

The Cell Ranger-filtered feature–barcode matrices for lines 104 and 121 under NAWM- and CDL-like stiffness conditions were imported into R v4.4.1 and Seurat v5.2.0 (Hao et al., 2024). Genes detected in at least three nuclei and nuclei with at least 200 detected genes were included during initial processing (min.cells = 3; min.features = 200). Genes shared across all four libraries were retained. Nuclei with >200 and <6,000 detected genes and <15% mitochondrial-transcript counts were retained. Samples were SCTransform-normalized individually (Hafemeister and Satija, 2019), integrated using 3,000 integration features (Stuart et al., 2019), and subjected to principal component analysis (PCA) and and shared-nearest-neighbor graph construction. The first 30 principal components were used for Louvain clustering at resolution 0.5 and UMAP visualization. Preprocessing records specified set.seed(1234) and parallel execution with future.seed = TRUE. The finalized Seurat object (seurat_obj_final.rds) contained 20,207 quality-controlled nuclei in 16 clusters (C0–C15). Library-specific QC metrics are given in **Supplementary Table S2**.

#### S2. Cluster-marker analysis and external annotation references

Cluster identities were assigned using a combination of cluster-specific marker genes, established lineage markers, cell-cycle activity and five prespecified transcriptional programs associated with OL/OPC, astrocytes, progenitors, neurons and the cell cycle. Genes preferentially expressed in each cluster relative to the remaining nuclei were identified using the Wilcoxon test in Seurat (min.pct = 0.25; logfc.threshold = 0.25), The RNA assay was LogNormalize-normalized (scale factor 10,000). The five transcriptional programs were evaluated using SeuratAddModuleScore used 100 control genes per program feature, 24 expression bins and seed = 1(Hao et al., 2024; Tirosh et al., 2016).; NEUROD6 was omitted from the neuronal program because it was not available in the query feature set. Per-nucleus scores were summarized as unscaled cluster means, with the combined internal evidence determining the working cluster identities. For secondary annotation, the adult human white-matter snRNA-seq reference from Jäkel et al. (2019; GSE118257) was compared with the finalized query clusters. Query RNA counts were LogNormalize-normalized (scale factor 10,000), and the reference RNA data were aligned with the authors’ official Celltypes annotations. Spearman correlations over 14,232 shared expressed genes compared 16 query clusters with 23 reference types represented by 17,799 reference nuclei. The dataset of Schirmer et al. (2019; PRJNA544731) was also examined as an exploratory external annotation reference. Downstream analyses retained the original C0–C15 cluster labels.

#### S3. Donor-specific differential expression and strict directional concordance

To identify consistent transcriptional responses to increased stiffness, differential gene expression between CDL-versus-NAWM expression was evaluated independently for lines 104 and 121 within each saved parent cluster on the joined Seurat RNA assay (Seurat v5.3.0; Hao et al., 2024). At least 20 nuclei were required in each condition for a donor-specific comparison. Joined RNA counts were LogNormalize-normalized (scale factor 10,000) and differential expression was assessed using the Wilcoxon rank-sum test implemented in Seurat,( FindMarkers; logfc.threshold = 0, min.pct = 0, min.cells.feature = 0 and min.cells.group = 0). Positive $\log_2$ fold changes indicate higher RNA expression under CDL-like stiffness. Gene-level P values were Bonferroni-adjusted across the 24,723-feature testing family. Genes were classified as strictly donor-concordant when they exhibited significant changes in expression in both donors(adjusted $P \leq 0.05$) and changed in the same direction, with $\log_2$ fold changes $>0.05$ in both donors (CDL-higher) or $<-0.05$ in both donors (CDL-lower).These comparisons evaluated nucleus-level expression differences within individual donor-derived cultures rather than differences across independent biological replicates.

#### S4. Gene Ontology and Reactome over-representation analysis

Strict donor-concordant CDL-higher and CDL-lower sets were analyzed separately with Gene Ontology Biological Process (clusterProfiler::enrichGO; Wu et al., 2021; Ashburner et al., 2000; The Gene Ontology Consortium, 2026) and Reactome (ReactomePA::enrichPathway; Yu and He, 2016; Ragueneau et al., 2026). Gene symbols were mapped to unique Entrez identifiers with bitr. The background derived from parent-cluster differential-expression tests performed with min.pct = 0 comprised 24,723 input symbols and 18,758 unique Entrez-mapped genes; Of these, 14,133 and 9,046 genes were represented in the GO and Reactome annotation backgrounds, respectively. At least five foreground and 20 background genes had to map successfully, and tested pathways contained 10–500 genes. The analysis documentation identifies clusterProfiler v4.10.1, ReactomePA v1.50.0, org.Hs.eg.db v3.20.0, GO.db v3.20.0 and reactome.db v1.89.0. Benjamini–Hochberg adjustment was applied separately for each annotation database, cluster and effect direction (Benjamini and Hochberg, 1995); adjusted $P < 0.05$ defined significant enrichment. All evaluated terms were retained for ranking (pvalueCutoff = 1 and qvalueCutoff = 1) to retain evaluated terms for ranking. The displayed terms comprised up to ten GO Biological Process and five Reactome terms with the lowest adjusted P values for each cluster–direction comparison. Figure display order was determined by adjusted P-value ranking.

#### S5. Myelin-associated transcript expression and lipid-associated gene programs

##### Myelin-associated marker expression

Myelin-associated transcript expression was examined in C0 (COP) and C4 (OPC1) using eight established markers of OL differentiation and myelin formation: MBP, PLP1, MOG, MAG, CNP, MYRF, UGT8 and CLDN11 (Dugas et al., 2006; Emery et al., 2009; Zöller et al., 2008; Gow and Devaux, 2008). Two additional markers, MOBP and OPALIN, were not available in our dataset. Two measurements were used to assess myelin-associated transcript expression: the percentage of nuclei with at least one detected UMI from any of these markers and the mean normalized expression of the eight markers among marker-positive nuclei (Fig. 6A). Undetected markers were assigned a value of zero when calculating average expression. Both measurements were calculated separately for each donor, cluster and stiffness condition. Individual marker expression and detection frequencies across all nuclei were also examined (**Supplementary Fig. S6A**).

##### Lipid-associated gene programs

Lipid-associated gene sets were obtained from the Gene Ontology Biological Process collection in MSigDB (version 2025.1.Hs; Broad Institute, 2025). To focus on genes relevant to OL biology, we restricted these gene sets to genes preferentially expressed in OL-lineage cells in the adult human white-matter dataset of Jäkel et al. (2019) or supported by independent published studies. Preferential expression was defined as at least 1.5-fold higher mean expression in an OL subclass compared with the average expression across non-OL cell types from the same donor, with each non-OL cell type weighted equally. Genes were additionally required to have a mean log-normalized expression $\geq 0.05$ and be detected in at least 5% of nuclei. Comparisons included at least three non-OL cell types, with a minimum of 15 nuclei per cell type or subclass. All expression criteria had to be met within the same OL subclass in at least two control donors. Twenty lipid-associated gene programs were examined for consistent responses to stiffness across both donors (**Supplementary Fig. S7A**). Four programs were selected for further presentation: phosphatidylcholine biosynthesis (13 genes), positive regulation of lipid localization (16 genes), sterol transport (35 genes) and cholesterol efflux (12 genes). To better distinguish these biological processes, genes annotated as both positive and negative regulators of lipid localization were removed from the positive-regulation program, and genes shared between positive regulation of lipid localization and sterol transport-associated programs were excluded from both. Cholesterol efflux was retained as a specific subset of sterol transport. Individual genes were selected independently of stiffness-associated differential-expression significance and direction, although the selection of programs for presentation was exploratory. Final gene lists and their corresponding GO identifiers are provided in **Supplementary Table S4**.

##### Expression analysis and statistics

Raw RNA counts were normalized by dividing gene-specific UMI counts by the total recovered UMIs per nucleus across all 24,723 retained RNA features and multiplying by 10,000. Normalized expression values were not log-transformed. Expression of each gene program was calculated by averaging normalized expression across its member genes and nuclei, with equal weighting of genes and nuclei. Lipid-associated expression was presented relative to the NAWM mean for the same donor and cluster (100%). Comparisons between NAWM and CDL were performed separately for each donor and cluster using two-sided Fisher's exact tests for marker detection frequencies and two-sided Wilcoxon rank-sum tests for expression. P values were adjusted using the Benjamini–Hochberg procedure (Benjamini and Hochberg, 1995), separately for each myelin-associated measurement (four comparisons each) and collectively for the evaluated lipid-associated gene-set variants (32 comparisons).

##### Sensitivity analyses

To assess whether differences in recovered RNA could influence the results, myelin-associated measurements were repeated using exact hypergeometric rarefaction to 1,500 and 2,500 UMIs among nuclei with sufficient recovered RNA. Additional comparisons standardized the conditions for both RNA recovery and the number of detected genes outside the marker panel (**Supplementary Fig. S6B**). Lipid-associated expression was additionally evaluated using alternative normalization methods, including aggregated RNA counts (pseudobulk) normalized using counts per million (CPM) and the trimmed mean of M-values (TMM) method (Robinson and Oshlack, 2010), and separate adjustments for RNA recovery and detected gene numbers (**Supplementary Fig. S7C**). These sensitivity analyses were descriptive and were not subjected to nucleus-level significance testing. Detailed computational procedures, gene-selection criteria and numerical outputs are available in the associated analysis repository.

#### S6. Cross-study comparison with human MS white-matter transcriptomes

##### S6.1. Whole-culture iPSC stiffness signature

To assemble a whole-culture signature, barcodes and donor–condition assignments were recovered from the finalized Seurat object for the four sequencing libraries. Raw RNA counts were read from the original Cell Ranger H5 matrices (38,606-feature universe) and aggregated within each library, not from integrated Seurat assay values. Genes with $\geq 1$ count per million (CPM) in at least two libraries were retained. Profiles were normalized with edgeR TMMwsp and converted to $\log_2$ CPM (prior.count = 2; Robinson and Oshlack, 2010; Chen et al., 2025). For each gene, CDL-minus-NAWM differences were calculated separately for lines 104 and 121; their arithmetic mean constituted the equal-weight iPSC signature. Spearman correlation of the mean gene-effect vector with each human disease-effect vector was calculated directly, rather than as a mean of donor-specific correlation coefficients.

#### S6.2. Human tissue cohorts and MS-versus-control models

Human expression contrasts were obtained separately from Lerma-Martin et al. (2024; GSE279180; LM24) and Macnair et al. (2025; EGAD00001009169; MAC25). For LM24, 16 initial libraries from six non-MS control and six secondary progressive MS donors were aggregated into 12 donor-level profiles; chronic-active and chronic-inactive material was combined at the donor level for the primary chronic-lesion comparison against six controls, using a robust edgeR quasi-likelihood disease-group model (Chen et al., 2025).The MAC25 lesion comparison used 62 lesion regions from 31 MS donors and 13 non-MS control white-matter samples from 13 donors. Lesion classes were active ($n = 21$), chronic-active ($n = 17$), chronic-inactive ($n = 13$) and remyelinated ($n = 11$). A separate MS NAWM-versus-control comparison used 17 MS NAWM regions and the 13 control samples. The lesion–control model used voom/limma with disease group, sex, scaled age and postmortem interval category as fixed effects, accounting for repeated donor regions with duplicateCorrelation (Ritchie et al., 2015; Phipson et al., 2016). The NAWM–control model used these covariates without repeated-region blocking. Gene-level P values were adjusted separately per contrast by the Benjamini–Hochberg procedure (Benjamini and Hochberg, 1995).

#### S6.3. Identifier harmonization and cross-study correlations

To ensure that corresponding genes were compared across datasets, gene identifiers were harmonized using GENCODE v49, stripping Ensembl version suffixes and mapping to standardized gene symbols (Mudge et al., 2025). Where several input identifiers mapped to a symbol, the available analysis records selected a representative gene-effect estimate by greatest absolute magnitude. Spearman correlations used shared finite, mapped, nonmitochondrial features, requiring at least 500 common genes per comparison; human adjusted-P thresholds did not define the correlation gene universe. The primary comparisons used 13,318 shared genes for LM24 chronic lesions, 13,330 for MAC25 lesions and 13,371 for MAC25 MS NAWM.

#### S6.4. Shared directional candidate ranking

To identify genes showing similar transcriptional responses to increased stiffness and MS pathology, candidate ranking was performed separately for LM24 and MAC25 lesion–control contrasts. Genes were ranked according to their expression changes in the iPSC cultures and the corresponding human dataset. Average ranks were assigned to tied values, and the standardized ranks from the two datasets were multiplied to obtain a combined score for each gene. Rankings were calculated before predefined exclusions of gene categories associated with technical or nonspecific responses, including cell-cycle, immediate-early and stress-response genes. For each human dataset, the highest-ranked genes with positive combined scores were considered, with the number selected corresponding to10% of eligible genes with positive scores were considered, with alphabetical ordering to break ties. Retained candidates additionally required a nonzero matching direction between iPSC and the human cohort, the same expression-change direction in both iPSC donors, and an absolute CDL-minus-NAWM effect $\geq 0.10$ $\log_2$ CPM in each line. The LM24- and MAC25-supported sets were intersected and ranked by median support across cohorts. Human false-discovery-rate estimates served as gene-display annotations and were not inclusion criteria. The primary comparison yielded 338 two-cohort shared directional candidate genes (225 higher; 113 lower). The highest-ranked ten genes per direction were displayed in the gene panel (planned main Fig. 7B). Values displayed for iPSCs are equal-weight CDL-minus-NAWM differences in $\log_2$ CPM; human columns display lesion-minus-control $\log_2$ fold changes.

#### S6.5. Hallmark and Reactome pathway comparison

Pathway over-representation analysis was performed independently for each human lesion cohort and each direction of the shared gene-effect response. The input genes comprised the cohort-specific supported directional sets rather than the 338-gene intersection. Hallmark sets came from MSigDB version 2026.1.Hs (Liberzon et al., 2015) and Reactome from release 95 (Ragueneau et al., 2026). One-sided hypergeometric tests used measurable protein-coding genes that passed the predefined exclusions and were represented in each pathway database as the background, with pathway sizes of 15–500 background genes. Benjamini–Hochberg adjustment was performed separately by cohort, database and direction, including tested zero-overlap terms (Benjamini and Hochberg, 1995). Pathways were considered shared when they were significantly enriched ($FDR < 0.05$) and contained at least three overlapping input genes in both cohorts. Reactome redundancy pruning applied a ≥80% overlap threshold to the smaller represented gene set across jointly measurable genes. The primary comparison retained ten shared enriched higher-direction pathways (planned main Fig. 7C). Fold enrichment was calculated separately for each cohort as (overlap count / foreground size) divided by (background pathway membership / background size). Cohort-specific FDR, overlap count and fold enrichment were retained for display.
