## Supplementary Figures and Legends for "Increased stiffness alters human glial differentiation and gene expression in a hybrid ECM-axon biomimetic model of chronic demyelination"

### Supplementary Figure Legends

**Figure S1. Attachment, survival and proliferation of hiPSC-derived glia is unaffected by matrix stiffness**. **A**. Quantitation of attached cells per field from total number of DAPI+ nuclei. **B**. Cell viability, expressed as the percentage of live cells per field. **C.** Quantitation of total proliferating Ki67+ cells. **D.** Proliferating Olig2+/Ki67+ cells per field. Cultures were grown on PAA hydrogels mimicking the stiffness of acute demyelinated lesion (ADL ~0.5 kPa), normal-appearing white matter (NAWM ~1.5 kPa), or chronic demyelinated lesion (CDL~7 kPa). Data represent the mean+/-SEM of 3 biological replicates (3-4 coverslip per experimental condition per cell line). Total cells counted: 250-1200 per culture. Two-way ANOVA with Tukey’s multiple comparison test was used for analyses.

**Figure S2.** List of genes used to calculate lineage and cell-state module scores (see **Fig. 3**). A total of 53 module-gene entries across five modules were used; 52 were detected in the dataset from hiPSC-derived glia. *Neuro6 was absent and was excluded from the neuronal module-score calculation. Module membership does not indicate differential gene expression or pathway enrichment in specific clusters.

**Figure S3. Global donor direction agreement across all tested genes prior to significance filtering.** Donor direction-agreement summary across all genes prior to significance filtering. A substantial proportion of genes exhibit discordant or donor-specific behavior, highlighting variability in transcriptional responses between donors. This underscores the importance of applying stringent donor-aware filtering to identify robust and reproducible transcriptional programs (**see Fig.4**)

**Figure S4. Rho-GTPase pathway genes enriched in OPC 1 cluster identified by ORA.** Dot plots of representative genes in Rho-GTPase/mechanotransduction pathways identified by over representation analysis (ORA) in C4 (OPC)1. Dot size represents the percentage of cells expressing each gene, and color indicates scaled average expression. Direct ORA overlap and additional canonical context genes are included. All displayed genes have BH-adjusted $P \leq 0.05$. Gene expression levels are not an indication of pathway activation.

**Figure S5. Exploratory pathway enrichment analysis in astrocyte cluster (C2).** Over-representation analysis (ORA) of differentially expressed genes in an astrocyte 1cluster (C2) under NAWM conditions. Enriched terms include pathways related to immune signaling and cellular activation; however, these enrichments are based on a small number of genes and should be interpreted cautiously.

**Figure S6. Myelin-associated transcript expression and detection in OL-lineage precursors.** **A.** Changes in detection frequency (left; percentage points) and mean normalized RNA expression across all nuclei (right; percentage change) for individual myelin-associated markers. Gray cells marked with an asterisk show absolute RNA changes for NAWM means below 0.05 RNA units. **B.** CDL-minus-NAWM differences in marker-positive nuclei (left; percentage points) and mean expression among marker-positive nuclei (right; RNA units), comparing observed values (outlined) with matched-depth and RNA-complexity estimates. RNA units are counts per gene per 10,000 retained UMIs. Red and blue indicate higher and lower values under CDL, respectively.

**Supplementary Figure S7. Lipid-associated transcriptional programs in OL-lineage precursors. A.** Mean normalized expression changes across 20 OL-supported lipid programs grouped by biological function. **B.** Expression changes in positive-only (28 genes), negative-only (14 genes) and dual-annotated (6 genes) regulators of lipid localization before overlap exclusion. **C.** Expression changes in the four lipid programs in **Fig. 6B–C** using direct normalized RNA, pseudobulk CPM, TMM-normalized pseudobulk CPM and adjustments for retained UMIs or detected features. The outlined cell marks the direction reversal after UMI adjustment. Values are percentage changes relative to matched NAWM means in C0 (COP) and C4 (OPC1), separately for each donor. Red and blue indicate higher and lower expression under CDL, respectively.

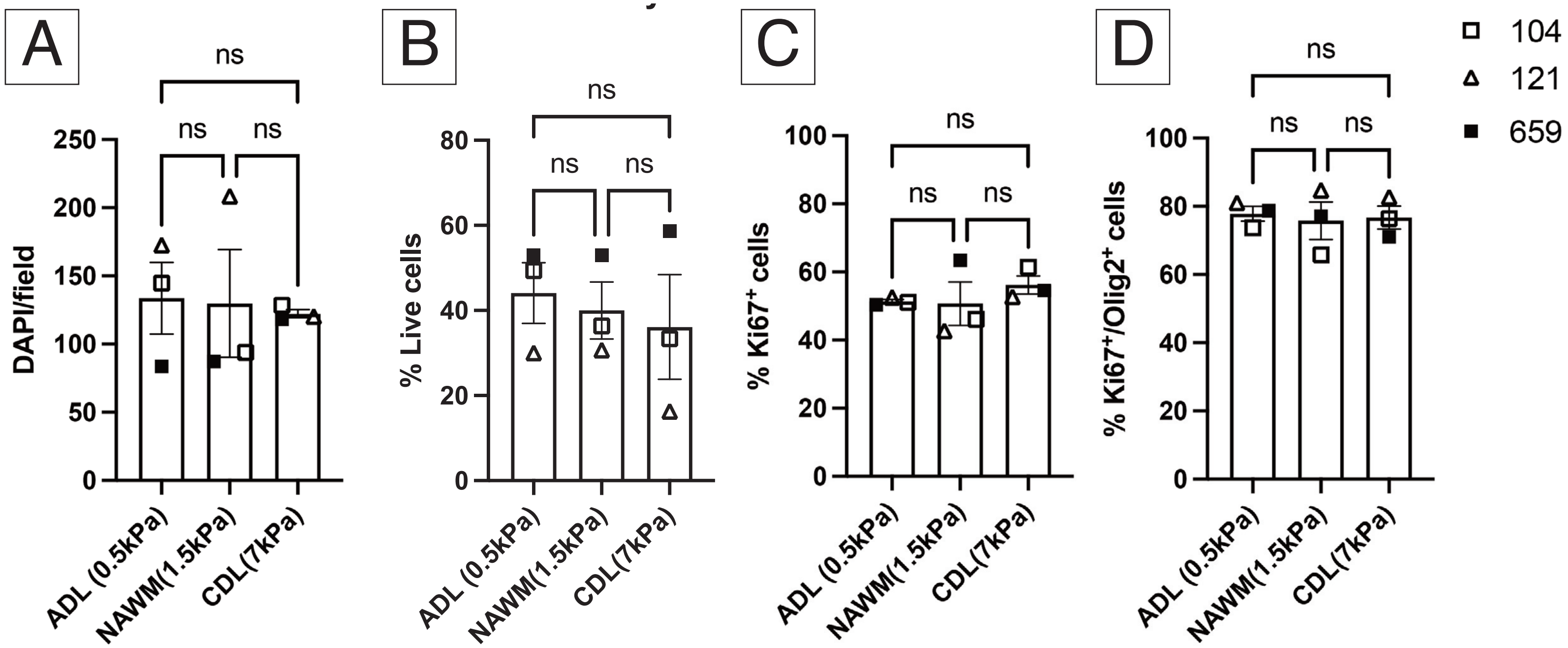

A
DAPI/field
250
200
150
100
50
0
ns
ns
ns
ADL (0.5kPa)
NAWM(1.5kPa)
CDL(7kPa)
B
% Live cells
80
60
40
20
0
ns
ns
ns
ADL (0.5kPa)
NAWM(1.5kPa)
CDL(7kPa)
C
% $Ki67^+$ cells
100
80
60
40
20
0
ns
ns
ns
ADL (0.5kPa)
NAWM(1.5kPa)
CDL(7kPa)
D
% $Ki67^+/Olig2^+$ cells
100
80
60
40
20
0
ns
ns
ns
ADL (0.5kPa)
NAWM(1.5kPa)
CDL(7kPa)
104
121
659

| OL/OPC | Astrocyte | Progenitor | Neuronal | Cell cycle |
| --- | --- | --- | --- | --- |
| PDGFRA | GFAP | SOX2 | DCX | MKI67 |
| CSPG4 | AQP4 | HES1 | STMN2 | TOP2A |
| PTPRZ1 | SLC1A2 | HES5 | TUBB3 | PCNA |
| SOX10 | SLC1A3 | VIM | ELAVL4 | UBE2C |
| OLIG1 | ALDH1L1 | NES | RBFOX3 | CENPF |
| OLIG2 | SOX9 | PAX6 | MAP2 | STMN1 |
| GPR17 | VIM | FABP7 | NEFL | |
| NKX2-2 | GJA1 | ASCL1 | NEFM | |
| TCF7L2 | SPARCL1 | DLL1 | NEUROD1 | |
| MYRF | IGFBP7 | DLL3 | NEUROD2 | |
| PLP1 | CD44 | | NEUROD6* | |
| MBP | | | | |
| MOG | | | | |
| MAG | | | | |
| CLDN11 | | | | |

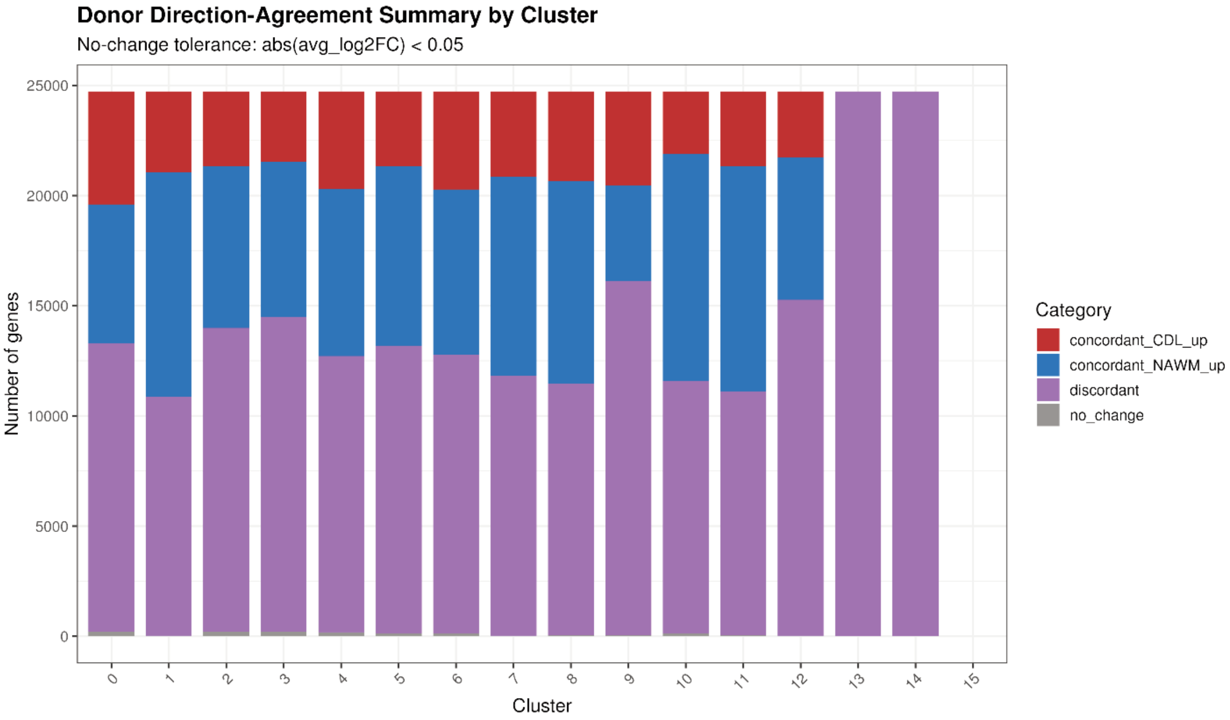

Donor Direction-Agreement Summary by Cluster
No-change tolerance: abs(avg_log2FC) < 0.05
Number of genes
25000
20000
15000
10000
5000
0
Cluster
Category
concordant_CDL_up
concordant_NAWM_up
discordant
no_change

### DE genes in the Rho-GTPase pathway identified in OPC1 (C4) cluster

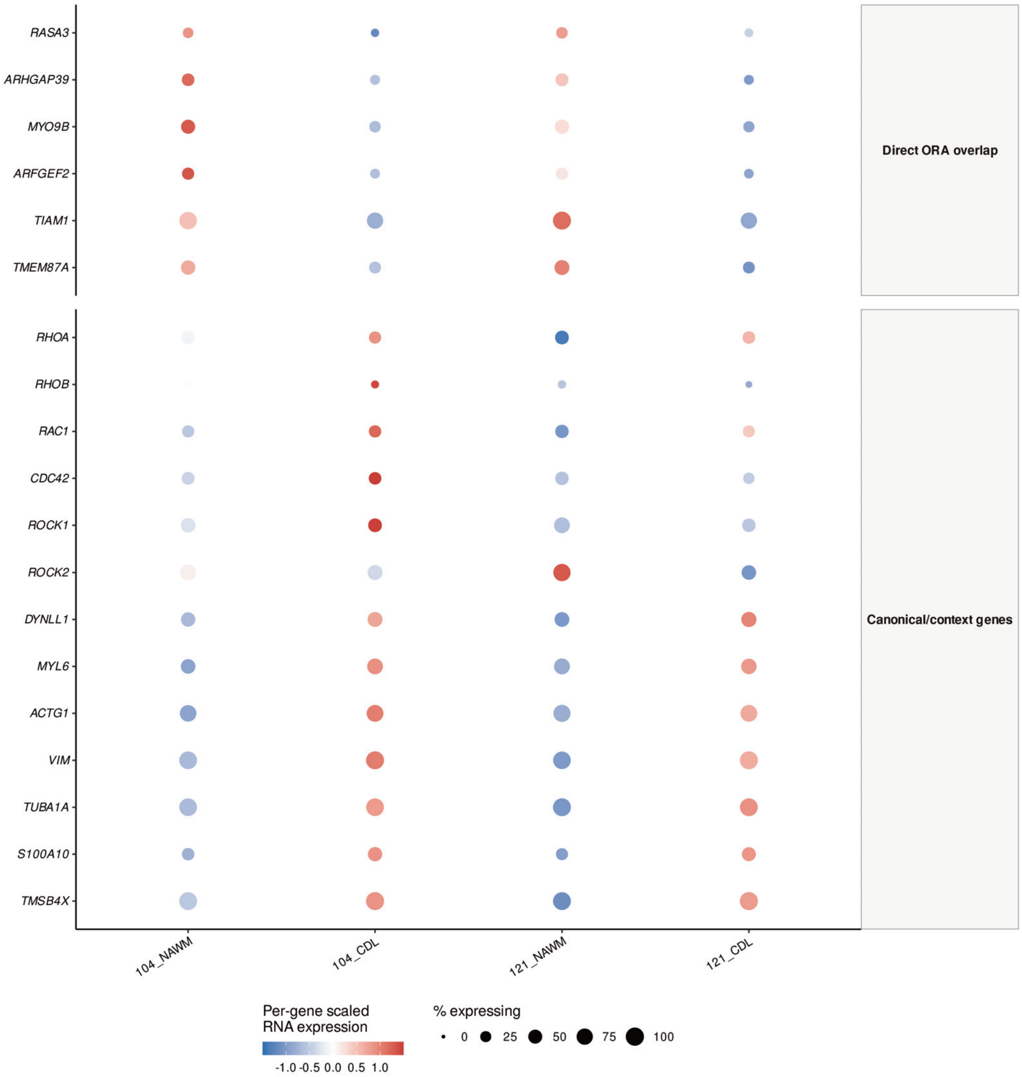

**A. ORA Top Pathways Astrocyte 1 (C2): NAWM-up**

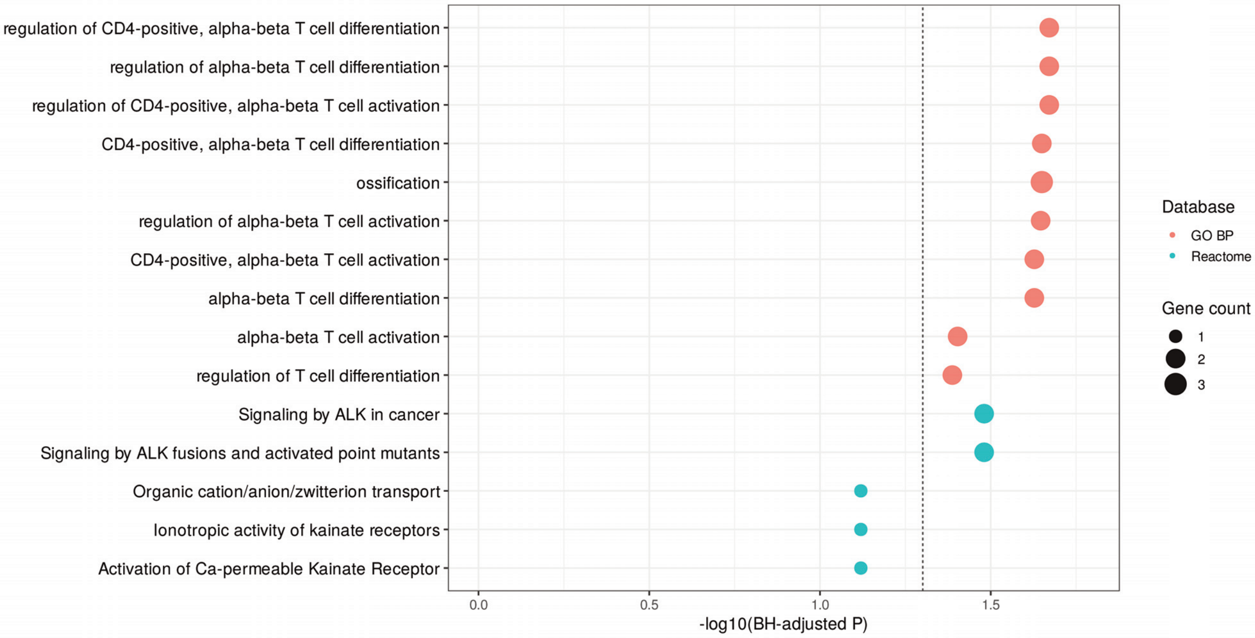

**B. Donor-concordant gene-level expression changes: CDL-up**

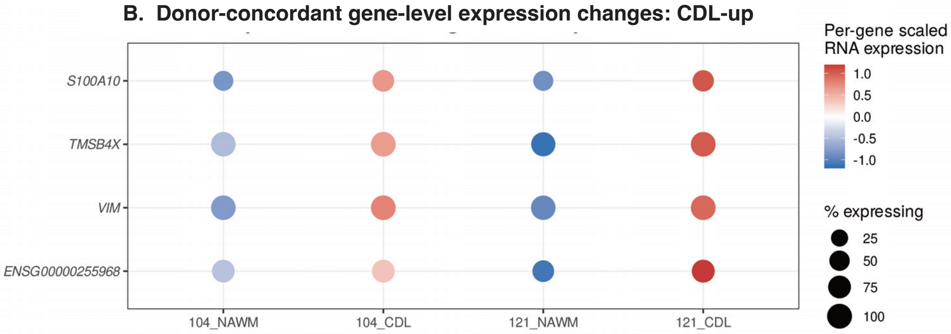

### Myelin-associated transcripts under CDL-like stiffness

Within each donor and cluster, relative to NAWM-like stiffness

**Blue: lower** **Red: higher**

#### A Individual myelin-associated marker expression and detection

##### Change in marker detection

Percentage points (CDL minus NAWM)

| | C0/104 | C0/121 | C4/104 | C4/121 |
|---|---|---|---|---|
| **MBP** | -2.6 | -4.1 | -1.2 | -2.9 |
| **PLP1** | -4.4 | -6.0 | -1.3 | -7.0 |
| **MOG** | +0.2 | +0.3 | +0.2 | 0.0 |
| **MAG** | +0.2 | -0.2 | -0.1 | 0.0 |
| **CNP** | -1.0 | -5.9 | -1.3 | -7.0 |
| **MYRF** | -0.7 | -2.1 | -5.8 | -3.9 |
| **UGT8** | -1.0 | -9.6 | -5.5 | -11.4 |
| **CLDN11** | +1.4 | -1.0 | +1.1 | -0.7 |

-10 0 +10 pp

##### Change in mean RNA expression

Percent change from NAWM; all nuclei

| | C0/104 | C0/121 | C4/104 | C4/121 |
|---|---|---|---|---|
| **MBP** | -25.7 | -26.9 | -0.5 | -29.8 |
| **PLP1** | -1.6 | -0.4 | +43.1 | -16.3 |
| **MOG** | +0.005* | +0.012* | +0.009* | 0.000* |
| **MAG** | +0.009* | -0.002* | -0.003* | 0.000* |
| **CNP** | +28.5 | +35.9 | +58.0 | +17.3 |
| **MYRF** | +19.3 | +0.8 | -73.5 | -31.4 |
| **UGT8** | +42.0 | +6.4 | +5.8 | +11.0 |
| **CLDN11** | +0.036* | -0.002* | +0.034* | +0.007* |

-60 0 +60 %

* Gray cells show absolute RNA change, not percent (NAWM mean <0.05 RNA units).
RNA units: normalized counts per gene per 10,000 retained RNA UMIs.

#### B Sensitivity to RNA recovery

##### Nuclei with any marker detected

Percentage points (CDL minus NAWM)

| | **Observed Fig. 6A** | 1,500 UMIs | 2,500 UMIs | Depth + features |
|---|---|---|---|---|
| **C0/104** | **-6.0** | +4.0 | +4.4 | +2.3 |
| **C0/121** | **-16.6** | +1.6 | +2.7 | +3.7 |
| **C4/104** | **-8.5** | +2.6 | +2.2 | +3.9 |
| **C4/121** | **-22.7** | -0.4 | -1.4 | -5.9 |

-25 0 +25 pp

##### RNA among marker-positive nuclei

Mean RNA units (CDL minus NAWM)

| | **Observed Fig. 6A** | 1,500 UMIs | 2,500 UMIs | Depth + features |
|---|---|---|---|---|
| **C0/104** | **+0.136** | +0.007 | +0.033 | +0.027 |
| **C0/121** | **+0.147** | -0.042 | -0.033 | -0.021 |
| **C4/104** | **+0.121** | +0.023 | +0.017 | +0.011 |
| **C4/121** | **+0.142** | +0.026 | -0.003 | -0.019 |

-0.15 0 +0.15 RNA units

Outlined: unadjusted Figure 6A. Sensitivity estimates are descriptive. Color limits do not cap cell values.

### Lipid-associated transcription in OL-lineage precursors

Signed CDL change from the paired NAWM mean (%)

#### A OL-supported curated lipid programs

Direct linear-normalized RNA

| | C0 104 | C0 121 | C4 104 | C4 121 |
| --- | --- | --- | --- | --- |
| **General lipid metabolism** | | | | |
| Lipid metabolic process | +2.4 | -3.7 | +0.4 | -3.9 |
| Lipid biosynthetic process | +3.9 | -5.3 | +1.5 | -4.3 |
| Regulation of lipid metabolism | +6.0 | -5.8 | +3.8 | -3.5 |
| **Cholesterol and sterol metabolism** | | | | |
| Cholesterol biosynthesis | -4.0 | +8.8 | -7.8 | +19.4 |
| Cholesterol homeostasis | +6.7 | -4.9 | +4.9 | -5.3 |
| **Fatty acid metabolism** | | | | |
| Fatty acid metabolism | +1.5 | -0.1 | +1.7 | -2.9 |
| **Phospholipid metabolism** | | | | |
| Phospholipid metabolism | -0.3 | -5.8 | -4.4 | -7.3 |
| Phosphatidylcholine biosynthesis | +25.4 | +13.5 | +19.0 | +6.4 |
| Phosphatidylcholine acyl remodeling | +13.5 | +15.2 | +16.3 | +5.8 |
| Phosphatidylethanolamine biosynthesis | +6.0 | -10.3 | -11.5 | -7.3 |
| **Sphingolipid and ceramide metabolism** | | | | |
| Sphingolipid de novo biosynthesis | +0.5 | -18.4 | +4.2 | -17.8 |
| Ceramide biosynthesis | -1.7 | -0.3 | -5.1 | -4.9 |
| **Glycolipids and galactolipids** | | | | |
| Glycosphingolipid biosynthesis | +4.6 | -2.4 | -1.3 | -9.1 |
| Galactolipid metabolism | +30.8 | +6.1 | +27.7 | +15.2 |
| **Lipid transport, uptake and efflux** | | | | |
| Cholesterol import | -6.2 | -7.1 | -9.0 | -6.6 |
| Receptor-mediated cholesterol uptake | -15.5 | +1.2 | -30.3 | +16.3 |
| Sterol transport | -4.9 | -2.9 | -4.5 | -4.5 |
| Cholesterol efflux | -9.2 | -2.2 | -9.7 | -5.9 |
| Lipid localization | +1.9 | +0.5 | +2.1 | -1.7 |
| Regulation of lipid localization | +5.8 | +8.8 | +7.5 | +5.9 |

#### B Directions of lipid localization regulation

Independent GO annotation; direct linear RNA

| | C0/104 | C0/121 | C4/104 | C4/121 |
| --- | --- | --- | --- | --- |
| Positive-only (28) | +12.3 | +19.3 | +14.6 | +11.0 |
| Negative-only (14) | +5.0 | -1.4 | +3.7 | +0.1 |
| Dual-annotated (6) | -12.5 | -11.3 | -8.0 | -8.4 |

Positive-only here precedes the cross-panel overlap exclusion.

#### C Normalization and complexity checks

Figure 6 memberships; descriptive effects only

| | RNA | CPM | TMM | UMI | Features |
| --- | --- | --- | --- | --- | --- |
| **Phosphatidylcholine biosynthesis (13)** | | | | | |
| C0 / 104 | +25.4 | +24.5 | +27.4 | +21.9 | +21.5 |
| C0 / 121 | +13.5 | +12.4 | +9.0 | +6.9 | +6.2 |
| C4 / 104 | +19.0 | +16.8 | +20.1 | +10.6 | +10.4 |
| C4 / 121 | +6.4 | +8.6 | +7.5 | **-2.6** | +0.3 |
| **Positive lipid localization regulators (16)** | | | | | |
| C0 / 104 | +23.1 | +22.5 | +25.4 | +13.0 | +14.0 |
| C0 / 121 | +28.0 | +25.0 | +21.2 | +5.4 | +8.2 |
| C4 / 104 | +27.3 | +27.5 | +31.0 | +20.5 | +20.8 |
| C4 / 121 | +22.8 | +23.8 | +22.5 | +1.8 | +6.6 |
| **Sterol transport (35)** | | | | | |
| C0 / 104 | -5.8 | -5.6 | -3.4 | -7.5 | -6.8 |
| C0 / 121 | -5.5 | -4.1 | -7.0 | -9.1 | -7.1 |
| C4 / 104 | -5.2 | -3.3 | -0.6 | -5.3 | -4.3 |
| C4 / 121 | -3.5 | -4.9 | -5.9 | -7.0 | -5.7 |
| **Cholesterol efflux (12)** | | | | | |
| C0 / 104 | -11.1 | -11.5 | -9.4 | -15.3 | -14.7 |
| C0 / 121 | -5.7 | -4.0 | -7.0 | -9.9 | -7.7 |
| C4 / 104 | -9.7 | -6.2 | -3.6 | -14.4 | -12.9 |
| C4 / 121 | -3.9 | -5.6 | -6.6 | -11.1 | -9.1 |

**Box: UMI-adjusted PC effect reverses for C4 / 121.**

No significance marks are applied to CPM or adjusted estimates.

**Lower in CDL** -32 0 +32 **Higher in CDL**

Color saturates at ±32%; values shown are not capped.
